# Transcription-rich loci buffer transgenes against HUSH silencing

**DOI:** 10.64898/2026.12.11.773277

**Authors:** John T. Atwater, Raquel Ordoñez, Jef D. Boeke

**Affiliations:** Institute for Systems Genetics, NYU School of Medicine, New York, NY, USA; Department of Biochemistry and Molecular Pharmacology, NYU Langone Health, New York, NY, USA; Department of Biomedical Engineering, NYU Tandon School of Engineering, Brooklyn, NY, USA

## Abstract

Transgene silencing is a pervasive yet paradoxical problem in mammalian genome engineering. Transgenes are often driven by housekeeping promoters that do not silence at their native genomic sites. Here we show in mouse embryonic stem cells (mESCs) that transcription-rich loci, such as housekeeping gene neighborhoods, buffer against transgene-intrinsic silencing by the HUSH complex (HUSHing). Transgenes that are weak HUSH targets, such as those containing introns and efficient terminators, are buffered almost completely. Stronger targets exceed this capacity and are only partially protected from HUSHing. We measured expression of an *Eef1a1* promoter transgene at thousands of genomic locations in cells with and without HUSH, and found the chromatin position effect to be almost entirely HUSH-dependent. Two opposing chromatin inputs predict how strongly the transgene is HUSHed at a given locus: sensitizing H3K9me3 acting over a few kilobases and protective transcription over tens of kilobases. Increasing regional transcription suffices to prevent HUSHing. Transplanting a 132 kb housekeeping gene cluster into a HUSH-sensitive locus protected an embedded transgene, and protection depended on the flanking promoters. Finally, we show that a HUSH-targeted transgene is bistable. Individual cells switch between high and low expression states, and genomic context sets the time spent in each. This work describes how genomic context and transgene structure control HUSHing, and provides principles for stable transgenesis.

## Introduction

Transgene silencing is a problem across genome engineering applications, including disease modeling in animals^1^, stem cell differentiation^2^, biologics production^3–5^, and gene therapy^6,7^. In some cases, silencing is logical both teleologically and biologically. For example, commonly used viral promoters and retroviral vectors contain sequences that are targeted for epigenetic repression^8–11^. In another example, non-viral random integration tends to produce long concatemer arrays, leading to repeat-induced silencing^12^. Randomly integrated transgenes may also end up in constitutive heterochromatin, leading to the accumulation of the repressive histone modification H3K9me3 and locus compaction^13^.

To avoid these problems, the current best practice is to place transgenes in genomic safe harbors (GSHs) under the control of native housekeeping promoters, such as the common *EEF1A1* promoter (often called the EF1α promoter). These measures do not consistently prevent silencing. That silencing often occurs in GSHs is not entirely surprising because GSH criteria are vague and potentially contradictory. A GSH is expected to lie more than 50 kb from any gene and more than 300 kb from cancer-related genes, outside of transcription units and regulatory elements, yet be transcriptionally permissive^14,15^. In practice, GSHs range from gene-rich loci (e.g., *AAVS1*, *CCR5*, *ROSA26*, and *H11*) to gene deserts (e.g., *ROGI1* and *ROGI2*^16^). Certain GSHs support stable transgene expression in some cellular contexts, but not others, and the mechanisms involved remain unclear^2,7,17–19^.

On the other hand, silencing of housekeeping promoter transgenes is unexpected. Housekeeping genes are often cell-essential, so their promoters must sustain expression reliably across cell types. For example, the gene *EEF1A1*, which encodes a critical factor in protein synthesis, is highly expressed across cells and tissues and yet its promoter is often silenced when used in transgenesis^7,20^.

One key difference between housekeeping genes and transgenes is genomic context. Housekeeping genes are often situated in clusters within transcription-rich genomic regions^21–23^. These gene clusters are structured, containing extensive pro-transcriptional promoter-promoter contacts^24^. Additionally, they appear to have syntax, as divergent arrangements are particularly common for proximal housekeeping genes^25,26^. Clustering has been proposed to boost transcription, reduce noise, and permit co-regulation^27–30^. We reasoned that this architecture might additionally protect against silencing.

Gene structure is another difference between housekeeping genes and transgenes. Transgenes typically contain long exons and few or no introns, making them targets for the HUSH complex^31^. The HUSH complex (composed of core proteins PPHLN1, MPP8, and TASOR) epigenetically protects mammalian genomes from invasion by intron-poor genomic parasites, particularly endogenous retroelements, such as LINE-1, and exogenous retroviruses^32,33^. The HUSH complex surveils a variety of transcribed loci, tracking with RNAPII and other transcription-associated proteins. In mESCs, most HUSH target loci are not repressed, indicating that HUSH recruitment is insufficient for silencing^34^. HUSH is triggered by unusual transcript features, including long, A-rich exons, leading the complex to bind the nascent transcript through PPHLN1^31,35^. HUSH then recruits SETDB1, which deposits H3K9me3, and MORC2, which compacts the locus^32,36^.

HUSH silencing (HUSHing) is affected by both genomic context and gene structure. HUSH was discovered as a mediator of position-effect variegation, acting on reporters that integrate in H3K9me3-rich heterochromatin^32^. Yet intronless and LINE1 transcript-containing transgenes are silenced irrespective of integration position^31^, implying a sequence-specific component that operates independently of chromatin context. How genomic context and gene structure interact to determine HUSHing remains unresolved.

Here we ask why housekeeping promoter transgenes silence whereas native housekeeping genes do not. We find that transcription-rich loci, including housekeeping gene neighborhoods, buffer transgenes against HUSHing. By testing diverse transgenes at a HUSH-resistant and a HUSH-sensitive locus, and a single transgene across the genome, we show how genomic context and transgene structure affect HUSHing. These rules guide the design of HUSH-resistant synthetic loci of up to 132 kb. We further find that a HUSH-targeted transgene occupies two interconverting, bistable expression states, with genomic context setting the fraction of cells in each. This work clarifies why HUSH silences some targets and not others, and provides principles for transgene design and GSH choice.

## Results

### The *Eef1a1* locus protects against HUSH silencing (HUSHing)

Housekeeping genes do not silence in their native loci, yet transgenes driven by housekeeping promoters are frequently silenced. We sought to understand this discrepancy using *Eef1a1* as a model gene. Our approach was to insert transgenes of varying similarity to the *Eef1a1* gene at two sites in mESCs: the endogenous *Eef1a1* locus and a “neutral,” GSH-like locus (Figure 1a). Comparing the same transgene at both sites distinguishes transgene-intrinsic silencing from properties conferred by the locus.

**Figure 1.**
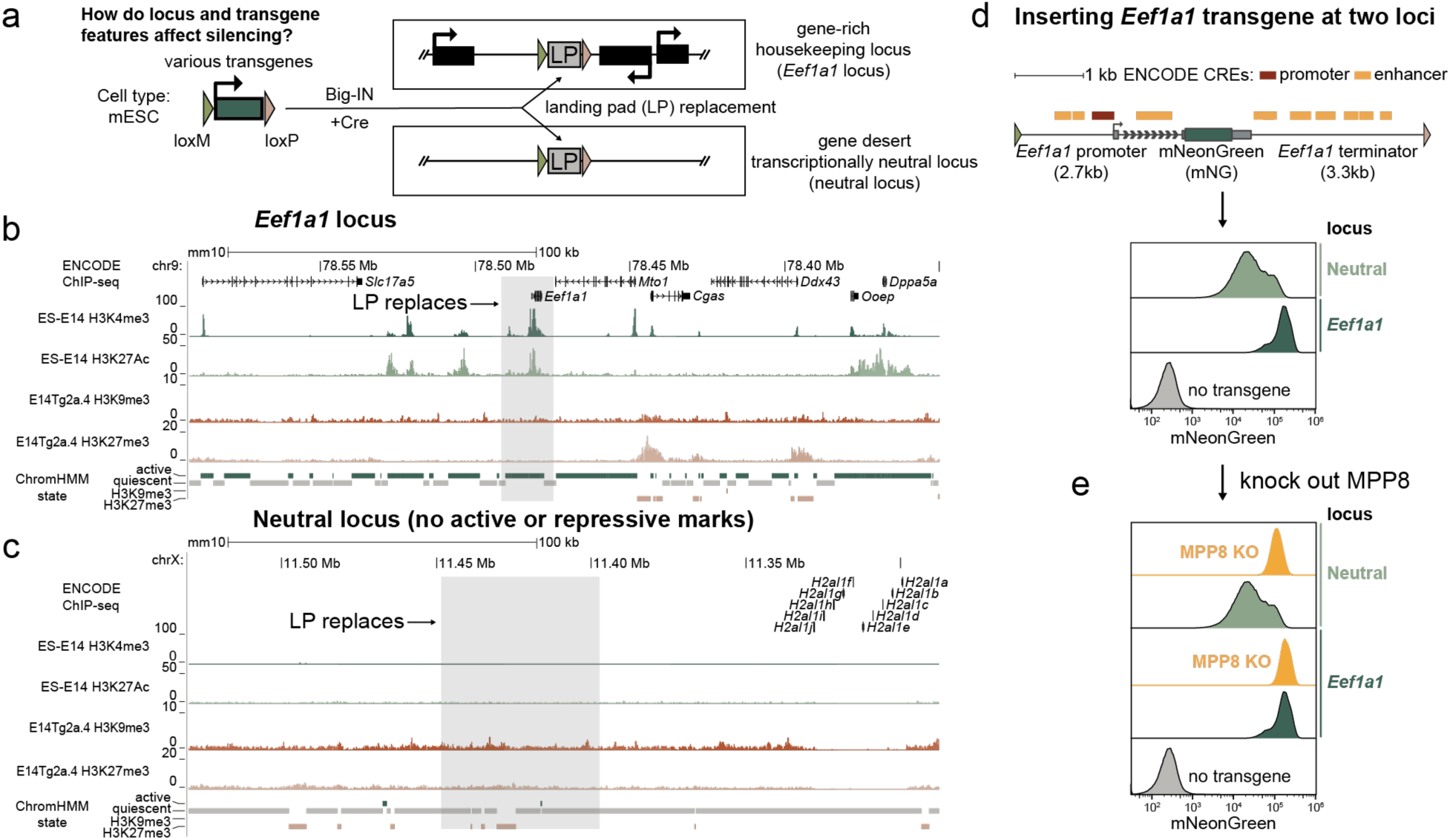
The *Eef1a1* housekeeping locus protects against HUSHing. **(a)** Experimental design. Transgenes flanked by heterotypic loxM and loxP sites were integrated at two loci in mESCs by replacing landing pads (LP) using the recombinase-mediated cassette exchange method Big-IN^38^. These loci were the gene-rich *Eef1a1* housekeeping locus and a transcriptionally neutral locus located in a gene desert. Comparing identical transgenes at both sites separates transgene-intrinsic from locus-encoded contributions to silencing. **(b,c)** Chromatin features at the *Eef1a1* and neutral loci (ENCODE ChIP-seq coverage for H3K4me3 and H3K27ac (ES-E14), and H3K9me3 and H3K27me3 (E14Tg2a.4)). ChromHMM state assignments are also shown (states described in Figure S3). Gray shading marks the region replaced by the landing pad. This included 16.8 kb at the *Eef1a1* locus, spanning the entire native promoter, coding and termination regions (b), and 53 kb at the neutral locus (c). The *Eef1a1* locus lies within a broadly active domain containing several genes, whereas the neutral locus is gene-poor and lacks active and repressive marks. **(d)** Top: transgene containing the full 2.7 kb *Eef1a1* promoter with its first intron, mNeonGreen (mNG) replacing the *Eef1a1* ORF from the ATG to the stop codon, and the 3.3 kb *Eef1a1* termination region spanning the interval to the adjacent gene *Mto1*. ENCODE candidate *cis*-regulatory elements (CREs) within the construct are shown above. Bottom: mNeonGreen fluorescence measured by flow cytometry for the transgene at the *Eef1a1* and neutral loci, with a no-transgene control. Expression is homogeneously high at the *Eef1a1* locus and lower and heterogeneous at the neutral locus. One representative clone of three tested is shown. All clones are shown in Figure S1b. **(e)** Transgene expression at the *Eef1a1* and neutral loci following knockout of MPP8 (orange) versus parental MPP8 wild-type distributions from (d). Heterogeneity is abolished at both loci, with a larger increase in expression at the neutral locus, identifying HUSH as the pathway responsible for the position-dependent silencing of this transgene. One representative clone of three tested is shown. All behaved similarly (Figure S1b).

Endogenous *Eef1a1* sits in a locus that is typical for housekeeping genes: it is surrounded by several genes within a broadly active chromatin domain (Figure 1b). In contrast, the neutral locus we chose is largely devoid of genes, activating or repressive marks, and 3D structure^37^. This locus is in the A compartment and is not associated with the nuclear lamina. Previous work shows that this locus supports robust transcriptional activity when regulatory elements are inserted^37^. These properties make this locus similar to other gene-desert GSH loci, such as ROGI1 and ROGI2^16^ (Figure 1c).

To facilitate repeated transgene deliveries, we inserted landing pads (LP) for Cre-mediated cassette exchange (Big-IN^38^) at both loci using CRISPR/Cas9. At the *Eef1a1* locus, the LP replaced a 16.8 kb region spanning the entire *Eef1a1* promoter, coding, and termination regions. At the neutral locus, the LP replaced a 53 kb region.

We first tested whether the *Eef1a1* proximal regulatory regions are sufficient to resist silencing, a reasonable starting hypothesis since housekeeping gene expression is thought to be driven largely by proximal promoter-associated elements rather than distal enhancers^39,40^. At each locus we integrated a transgene containing the full 2.7 kb promoter region including the first intron, an mNeonGreen reporter replacing the *Eef1a1* open reading frame, and an extended 3.3 kb termination region spanning the entire interval between *Eef1a1* and the adjacent gene *Mto1*. At the *Eef1a1* locus, expression of this construct was homogeneously high with a very small left-skewed tail, whereas expression at the neutral locus was much lower and heterogeneous (Figure 1d).

The *Eef1a1* proximal regulatory regions are therefore insufficient to prevent silencing of this transgene, suggesting that the broader genomic environment is the major determinant. The low-expressing tail at the *Eef1a1* locus points to a second, transgene-intrinsic contribution. One candidate is the mNeonGreen coding sequence, which comprises a single long exon and is therefore a potential HUSH substrate^31^. Although its transcript (∼700 bp) falls below the reported ∼1 kb length threshold for HUSHing^31^, a similar *EEF1A1* promoter-driven transgene was HUSH-silenced in the relatively gene-poor *Sox2* locus^41^.

To test whether HUSH causes silencing at either locus, we knocked out MPP8, a core HUSH component, in both transgene lines (immunoblot knockout validation in Figure S1a). Any heterogeneity was abolished in both, with a larger effect seen at the neutral locus (Figure 1e; replicates shown in Figure S1b), identifying HUSHing as the mechanism underlying both position-dependent and transcript-dependent silencing of this transgene.

### The *Eef1a1* locus buffers transgene-intrinsic HUSH signals

We next asked how transgene features affect HUSHing at each locus. One crucial feature is introns, which are known to protect transgenes against HUSH^31^. Restoring the full complement of *Eef1a1* introns, by placing the *Eef1a1* ORF with its seven introns in frame upstream of P2A-mNeonGreen, reduced HUSHing at the neutral locus, whereas removing the single promoter region intron increased it (Figure 2a). At the *Eef1a1* locus, by contrast, all three constructs were expressed similarly and showed little response to MPP8 loss, implicating genomic context as a buffer against silencing associated with low intron content.

**Figure 2.**
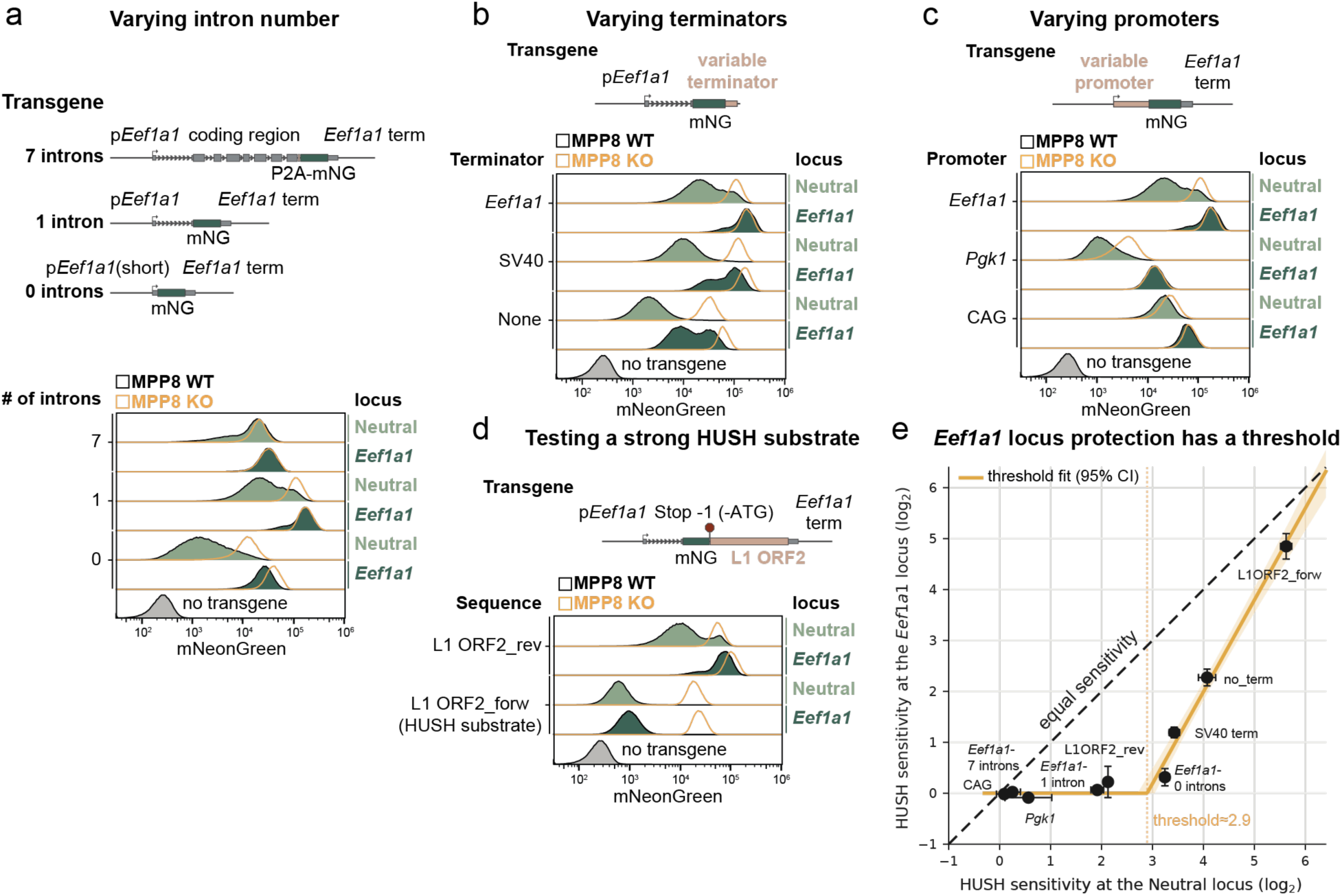
The *Eef1a1* locus buffers transgene-intrinsic HUSHing. **(a–d)** Measuring the HUSH sensitivity of transgene variants at the *Eef1a1* and neutral loci. All variants were assayed by flow cytometry in MPP8 wild-type (black outline, filled) and MPP8 knockout (orange outline) cells. Schematics above each panel show which transgene feature was varied. All other transgene features were as in the parental construct (Figure 1d). A no-transgene control is shown at the bottom of each panel. One representative clone is shown per condition. Replicates (n=3 per condition) are shown in Figure S1b. **(a)** Varying intron content. Seven introns: the full *Eef1a1* ORF is included upstream of P2A-mNG. One intron: the parental construct retaining the promoter intron (as in Figure 1d). Zero introns: a shortened *Eef1a1* promoter with the intron deleted. Removing introns increased HUSH-dependent silencing more at the neutral locus than *Eef1a1* locus. **(b)** Varying the terminator. The 3.3 kb *Eef1a1* termination region was replaced by an SV40 polyadenylation signal or omitted entirely. Both substitutions increase silencing at both loci, with a more pronounced effect seen at the neutral locus. **(c)** Varying the promoter. The *Eef1a1* promoter was replaced by the *Pgk1* or CAG promoters. Promoter identity has little effect at the *Eef1a1* locus. Substantial silencing is seen at the neutral locus only for the *Eef1a1* and *Pgk1* promoters. **(d)** Testing a strong HUSH substrate. The human LINE-1 ORF2 sequence was inserted downstream of mNeonGreen in the sense (forward) or antisense (reverse) orientation. Both ORF2 sequences were transcribed but not translated. Each omitted a start codon and was placed with a 1 base pair frameshift after the mNG stop codon. The sense-orientation ORF2 reporter was strongly silenced at both loci. **(e)** HUSH sensitivity for all transgene variants at the *Eef1a1* and neutral loci. HUSH sensitivity was defined as mean(log2 mNeonGreen in MPP8 KO) – mean(log2 mNeonGreen in MPP8 WT). Error bars are the standard error of that difference. The dashed line indicates equal sensitivity at both loci. All points sat below this line, indicating that the *Eef1a1* locus buffered against HUSHing. These data support a threshold model: the *Eef1a1* locus protects weak HUSH substrates almost completely and past an approximate threshold (∼2.9 log2), transgenes at the *Eef1a1* locus show significant silencing. The solid line shows this thresholding as a segmented fit, with the breakpoint as the dotted orange line.

Altering the terminator region had a more substantial impact. Replacing the 3.3 kb *Eef1a1* termination region with an SV40 poly-A signal produced substantial silencing at both sites, only marginally less than omitting the terminator entirely (Figure 2b). Silencing was nonetheless consistently weaker at the *Eef1a1* locus, indicating that the locus partially offsets this HUSH signal without eliminating it. We reason that the SV40 signal terminates inefficiently and allows readthrough transcription, consistent with the known coupling between termination defects and HUSHing^34^.

The promoter also affected HUSHing, but to a lesser extent than the terminator. The *Eef1a1, Pgk1*, and CAG promoters showed little silencing at the *Eef1a1* locus, and only *Eef1a1* and *Pgk1* showed appreciable HUSHing at the neutral locus (Figure 2c). Protection by the *Eef1a1* locus is therefore not specific to its own promoter and HUSH does not target all promoters equally.

None of these constructs, however, resembled a natural HUSH target. We therefore placed the human LINE-1 ORF2 sequence downstream of mNeonGreen such that it was transcribed but not translated. When in the forward orientation, ORF2 produced near-complete silencing at both loci, with only slightly more expression at *Eef1a1*. Reverse-complemented ORF2 was only substantially silenced at the neutral locus, consistent with the strand-specific nature of LINE-1 HUSHing (Figure 2d). Locus-encoded protection can therefore be overwhelmed by a sufficiently strong HUSH substrate.

Comparing HUSH sensitivity (defined as log2 expression(ΔMPP8) – log2 expression(WT MPP8)) for all nine transgenes across the two loci helped to resolve the relationship between locus and transgene effects on HUSHing (Figure 2e). Every construct was less HUSH-sensitive at the *Eef1a1* locus than at the neutral locus, yet the relative degree of HUSHing was preserved at both sites. This suggests that the protective *Eef1a1* locus buffers against transgene-intrinsic silencing. Buffering was not uniform across the range: constructs that were HUSHed less than approximately 2.9 log2 at the neutral locus showed little silencing at the *Eef1a1* locus, whereas stronger substrates were HUSHed at both. These data best support a threshold model in which the *Eef1a1* locus absorbs weak silencing signals entirely, but only partially offsets strong ones.

Together, these results show that the *Eef1a1* locus buffers transgene-intrinsic silencing signals across a range of promoters, terminators, and intron configurations. The degree of protection depends on the strength of the trigger: weak substrates are largely buffered while a natural HUSH target is strongly silenced at both loci. Genomic context therefore determines the degree of HUSHing for a given reporter, raising the question of what distinguishes HUSH-protective from HUSH-sensitizing chromatin genome-wide.

### HUSH is the major determinant of the chromatin position effect

To measure how genomic context affects HUSHing, we adapted TRIP^42^, a multiplexed reporter assay, to an mESC line in which MPP8 is tagged with an auxin-inducible degron^34^ (Figure 3a). A library of *Eef1a1* promoter reporters (transgene as in Figure 1d) with 5’ UTR barcodes was integrated by piggyBac transposition. The data above showed this reporter to have intermediate intrinsic HUSH sensitivity, so we reasoned that it would make a suitable probe for measuring position-dependent HUSH sensitivity. Expression for each reporter, defined as barcode counts in reporter RNA divided by counts in genomic DNA, was measured in MPP8-intact (−auxin) and MPP8-degraded (+auxin) conditions (mean replicate r = 0.85; Figure S2a). Inverse PCR mapping yielded 11,148 unambiguously mapped reporters (Figure S2b).

**Figure 3.**
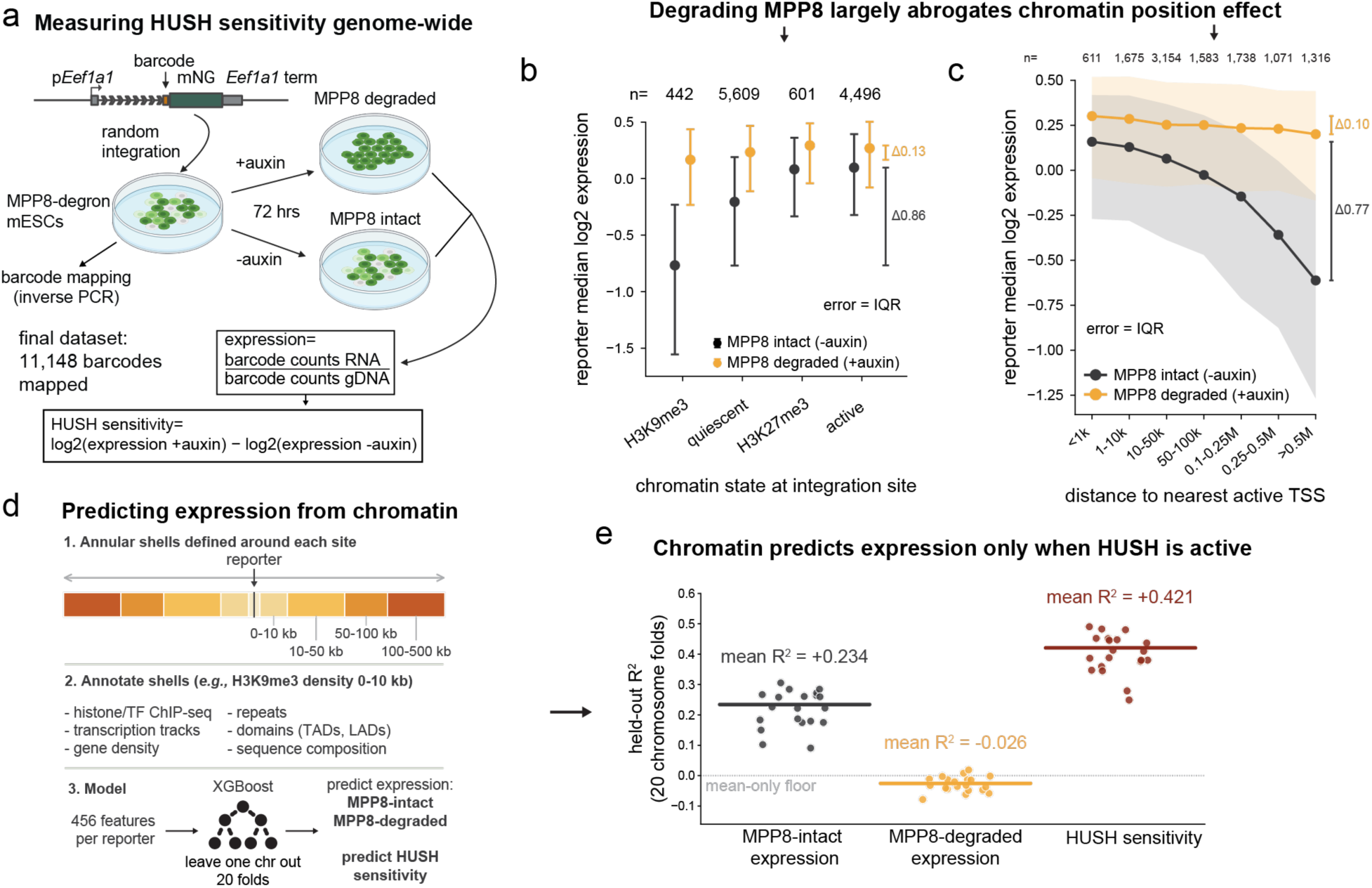
HUSH is the major determinant of the chromatin position effect. **(a)** Design of a genome-wide HUSH sensitivity screen. A library of 5’ UTR barcoded *Eef1a1* promoter–mNeonGreen reporters (transgene as in Figure 1d) was integrated using the piggyBac transposase in mESCs carrying an auxin-inducible degron on MPP8^34^. The pool was split and cultured with auxin (MPP8 degraded) or without (MPP8 intact) for 72 h (2 replicates per condition per pool). Expression for each reporter was equal to the barcode counts in RNA divided by the counts in genomic DNA. HUSH sensitivity is equal to log2(expression +auxin) – log2(expression -auxin). Integration sites were mapped by inverse PCR, yielding 11,148 unambiguously mapped reporters. **(b)** Median reporter expression by ChromHMM state at the integration site, with MPP8 intact (black) or degraded (orange). Error bars indicate interquartile range. The number of integrations per state is indicated above. Expression depends strongly on chromatin state when MPP8 is intact and is largely state-independent after MPP8 degradation. **(c)** Median reporter expression versus distance to the nearest active transcription start site (TSS). Shaded bands indicate the interquartile range. The number of integrations per distance is indicated above. Expression declines with increasing distance when MPP8 is intact (Δ0.77 log2 across the range) but is nearly flat after MPP8 degradation (Δ0.10). **(d)** Chromatin annotation and modeling scheme. Each integration site was annotated with 456 features, including histone and transcription factor ChIP-seq, RNA-seq, gene density, repeats, sequence composition. Signal for each feature was calculated within five annular shells centered on the reporter (integration site, 0–10 kb, 10–50 kb, 50–100 kb, 100–500 kb). XGBoost models were trained to predict reporter expression in each condition and HUSH sensitivity, with performance evaluated by leave-one-chromosome-out cross-validation. **(e)** Held-out R^2^ for each model. One point is shown per chromosome fold. Chromatin features predict reporter expression when MPP8 is intact (mean R^2^ = +0.234) but not after MPP8 degradation (mean R^2^ = −0.026). The HUSH sensitivity model performs best (mean R^2^ = 0.421), as reporter-intrinsic variance cancels in the sensitivity ratio (see Figure S4). This model was used in subsequent analyses.

Degrading MPP8 shifted the reporter expression distribution upward, indicating broad de-silencing (Figure S2c). To determine how local chromatin affects expression, we assigned each integration site to one of four ChromHMM states: active, H3K27me3, quiescent, or H3K9me3 (state definitions in Figure S3). Consistent with previous work^42^, median expression in the MPP8-intact condition was highest at the active state (promoter and enhancer) and lowest at quiescent and H3K9me3 states. This relationship is called the chromatin position effect^42^. Strikingly, degrading MPP8 largely eliminated chromatin dependence for all states (Figure 3b). Distance-based measures showed the same pattern: with HUSH active, expression declined with increasing distance from the nearest active TSS. This trend was largely lost upon MPP8 degradation (Figure 3c). Interestingly, this flattening extended to the H3K27me3 state, suggesting that Polycomb does not detectably affect this transgene.

To test more exhaustively whether any chromatin features explain expression in the absence of HUSH, we annotated each reporter with surrounding chromatin features (histone modifications, gene density, repeat content, and others) measured in annular shells (integration site, 0-10 kb, 10-50 kb, 50-100 kb, 100-500 kb), producing 456 features in total (annotation scheme in Figure 3d; full list in Table S1). We trained XGBoost models to predict expression in the MPP8-intact and MPP8-degraded conditions, evaluated over 20 leave-one-chromosome-out folds. These features recovered substantial signal for MPP8-intact expression (mean R^2^ = 0.234), yet for the MPP8-degraded condition they predicted expression no better than the mean (mean R^2^ = −0.026). The state and distance relationships in Figures 3b and c, together with this absence of residual predictable signal, indicate that chromatin context influences this reporter almost entirely through HUSH.

A model trained on HUSH sensitivity performed better than the MPP8-intact expression model (mean R^2^ = 0.421; Figure 3e). Reporter-intrinsic variance, notably the 5′ UTR barcode, contributed to expression in both conditions and canceled in the sensitivity calculation (Figure S4). The sensitivity model is therefore better powered to detect chromatin dependence. We use this model in the analyses below.

Together, these results identify HUSH as the major determinant of the chromatin position effect for the *Eef1a1* promoter transgene tested. This implies that active chromatin prevents repression more than it boosts expression. The *Eef1a1* promoter is known to be relatively unresponsive to enhancers^39^, so how HUSH and chromatin affect other promoters remains to be tested.

### Local sensitizing H3K9me3 and regional protective transcription tune HUSH sensitivity

We next asked which chromatin features explain HUSH sensitivity. Genomic features are heavily intercorrelated. SINE repeats, for example, are enriched within active chromatin but may have no causal effect on sensitivity^21^. To determine a set of non-redundant chromatin features, we performed a greedy forward search with our XGBoost model, adding features one at a time until performance saturated (Figure 4a). We kept features grouped across all distance shells so that each step added a complete annotation. H3K9me3 was the most informative single feature (R^2^ = 0.259). Adding H3K36me3 increased R^2^ to 0.397 and H3K4me1 to 0.407, within 0.014 of the full 456-feature model (R^2^ = 0.421). Substituting other transcriptional features (H3K27ac, RNA-seq, POLR2A, DNase, H3K4me3) for H3K36me3 or H3K4me1 produced comparable models, indicating that transcription represents a single feature class (Figure S5a).

**Figure 4.**
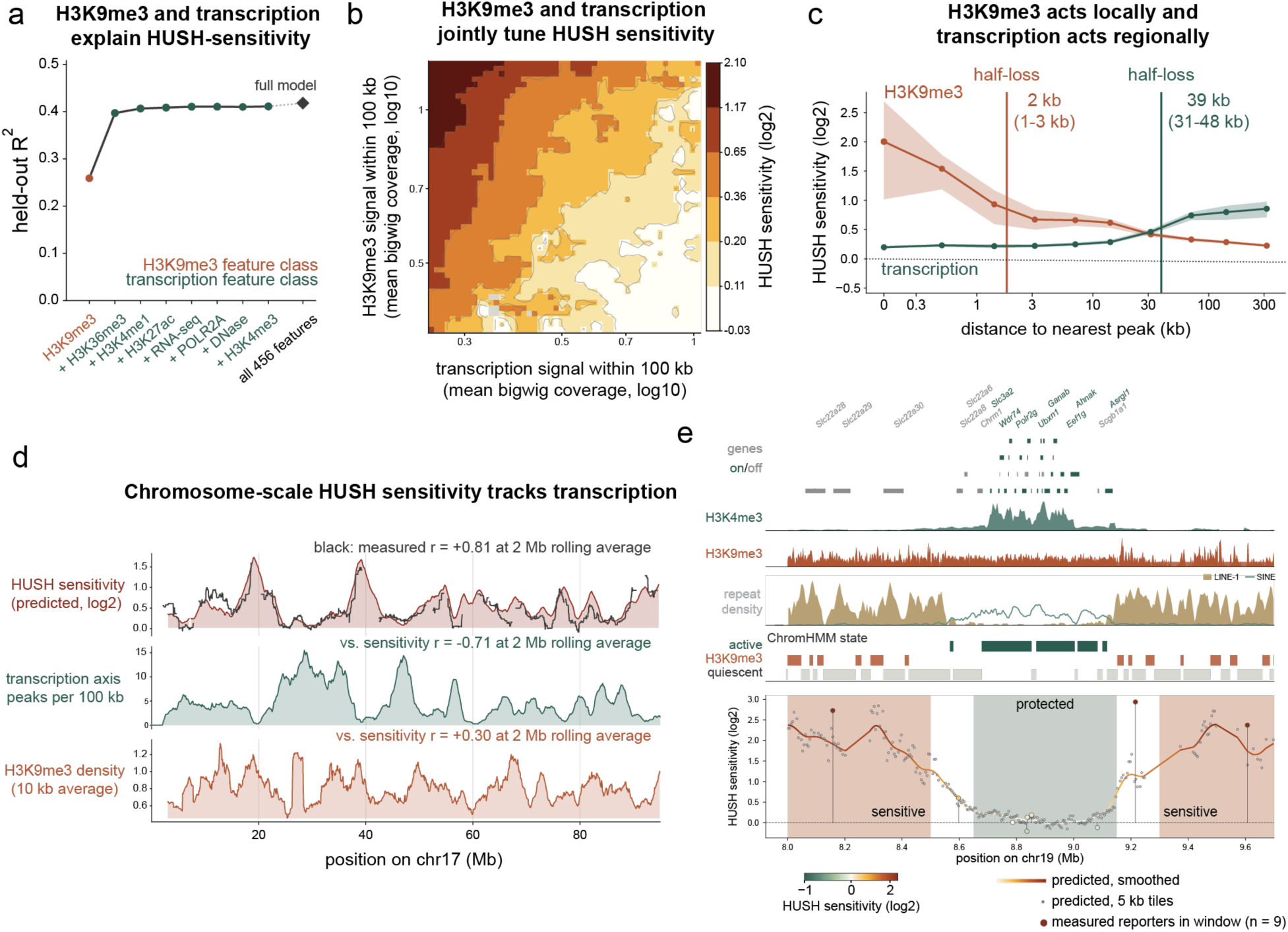
Local H3K9me3 and regional transcription tune HUSH sensitivity. **(a)** Greedy forward feature search to determine minimal feature set that explains HUSH sensitivity. Features grouped across distance shells were added one at a time to the HUSH sensitivity model until held-out performance saturated. H3K9me3 was the most informative single annotation (R^2^ = 0.26). Adding H3K36me3 and H3K4me1 reached R^2^ = 0.41, within 0.01 of the full 456-feature model (R^2^ = 0.42, diamond). Feature labels are colored by axis: H3K9me3 (rust) and transcription (green). **(b)** Median HUSH sensitivity for reporters with varying proximal levels of H3K9me3 and transcription, measured as the average signal within a 100 kb window. Sensitivity increases monotonically with H3K9me3 at every level of transcription and decreases monotonically with transcription at every level of H3K9me3. **(c)** Median HUSH sensitivity as a function of distance to the nearest H3K9me3 peak (orange) or transcription-associated peak (green). Shaded bands indicate 95% confidence intervals. Vertical lines mark the fitted half-loss distance for each axis, with bootstrap intervals shown in parentheses. The H3K9me3 effect decays over a shorter distance than the transcription axis. **(d)** Predicted HUSH sensitivity along chromosome 17 (2 Mb rolling average, red) overlaid with measured values. Below: the density of transcription-axis peaks per 100 kb and H3K9me3 density (10 kb average) over the same interval, with their correlations to predicted sensitivity. Sensitivity is organized into megabase-scale domains that track transcription (r = −0.71) better than H3K9me3 density (r = 0.30). **(e)** Example locus on chromosome 19. Top: gene annotations with expressed genes (TPM > 1) in green and silent genes in gray, H3K4me3 and H3K9me3 ChIP-seq coverage in mESCs, LINE-1 and SINE repeat density, and ChromHMM state assignments. Bottom: predicted HUSH sensitivity for 5 kb tiles (points) with a smoothed trace and measured values for the nine reporters in the window (dark red). A region protected against HUSH (green shading) coincides with a gene-dense, SINE-rich, H3K4me3-marked domain. This region is flanked by sensitive regions (red shading) enriched for quiescent chromatin, H3K9me3 and LINE-1 repeats.

Transcription is correlated with other chromatin features that could affect HUSH through orthogonal mechanisms, including replication timing, A/B compartment, and histone occupancy and turnover. Adding these features to the model did not recover the performance of the seven transcription assays (Figure S5b), indicating that the transcription axis is not reducible to these properties as currently measured. These features are themselves largely consequences of transcription, so this analysis does not identify which transcription-associated mechanism acts on the transgene. We therefore refer to the two informative feature classes simply as the H3K9me3 and transcription classes.

Although H3K9me3 and transcription are anticorrelated, each provides unique explanatory power. Removing each class from the model shows that H3K9me3 and transcription uniquely account for 26% and 37% of the explained variance, respectively (Figure S5c). This partial independence is consistent with the distribution of the marks themselves, as H3K9me3 peaks are frequently found within highly euchromatic regions, unlike, for example, lamina-associated domains (LADs) and young LINE-1 elements, which are excluded from these regions (Figure S5d). Binning reporters by mean H3K9me3 and transcription signal within 100 kb shows that the two act jointly (Figure 4b). Sensitivity increases with H3K9me3 at every level of transcription and decreases with transcription at every level of H3K9me3.

Transcription and H3K9me3 affect HUSH sensitivity over different distances (Figure 4c). Reporters overlapping H3K9me3 peaks showed the highest HUSH sensitivity (median 2.0 log2), whereas those overlapping transcription-associated peaks showed almost none (0.11). Away from these peaks, HUSH sensitivity decayed with distance, with half-maximal effects at 2 kb for H3K9me3 and 39 kb for transcription. Fitting the model to each annular shell alone showed the same contrast in range. H3K9me3 was most predictive at the integration site and within 10 kb and fell away sharply beyond it, whereas the transcription-associated assays peaked at 10–50 kb and retained predictive power out to 100–500 kb (Figure S5e). This difference in range provides further evidence that the two feature classes are not opposing readouts of a single chromatin property, but reflect distinct processes: a short-range, local effect of H3K9me3 and a regional effect of transcription. Because H3K9me3 acts only over a short range, most reporters lie outside its range, and the variation in sensitivity among them is explained by the transcription axis alone. A substantial fraction of HUSHing therefore reflects the absence of transcriptional protection rather than the presence of heterochromatin.

Along chromosome 17, shown as a representative example (all chromosomes in Figure S6), predicted HUSH sensitivity closely tracks measured values (r = 0.81, 2 Mb rolling average), forming distinctive peaks and valleys (Figure 4d). At this scale, HUSH sensitivity anticorrelates strongly with transcription (r = −0.71) but only weakly with H3K9me3 density (r = 0.30), consistent with the relatively short range of the H3K9me3 effect. Zooming in on an example locus on chromosome 19, a protected region occupies the center, flanked on both sides by sensitive regions (Figure 4e). The protected region is dense with active genes and SINE elements, while the flanking regions are enriched for quiescent chromatin, H3K9me3, and LINE-1 repeats. The protected region contains several housekeeping genes, consistent with the protection observed at *Eef1a1* (Figures 1–2), and housekeeping loci are broadly predicted to be protective genome-wide (Figure S7a). Protection is not specific to gene class, however, as transcriptional activity predicts protection regardless (Figure S7a). Housekeeping loci are simply particularly transcription-rich. Furthermore, HUSH protection generally increases with the amount of proximal transcription and with how deeply the transgene sits within an active domain (Figure S7b-e).

### A synthetic housekeeping locus confers HUSH resistance

We next tested whether transcription-rich neighborhoods are sufficient to prevent HUSHing by engineering an ectopic housekeeping locus at a HUSH-sensitive site. We chose a 132 kb human region containing several housekeeping genes, with the most active gene, *GAPDH*, near its center (hereafter called the *GAPDH* locus; Figure 5a and Figure S8a). Micro-C in hESCs reveals a network of promoter-promoter contacts spanning the domain, consistent with the promoter-assembly architecture described for housekeeping clusters^24^. The mouse *Gapdh* locus is highly syntenic with the human version; we used the human locus to avoid read-mapping ambiguity.

**Figure 5.**
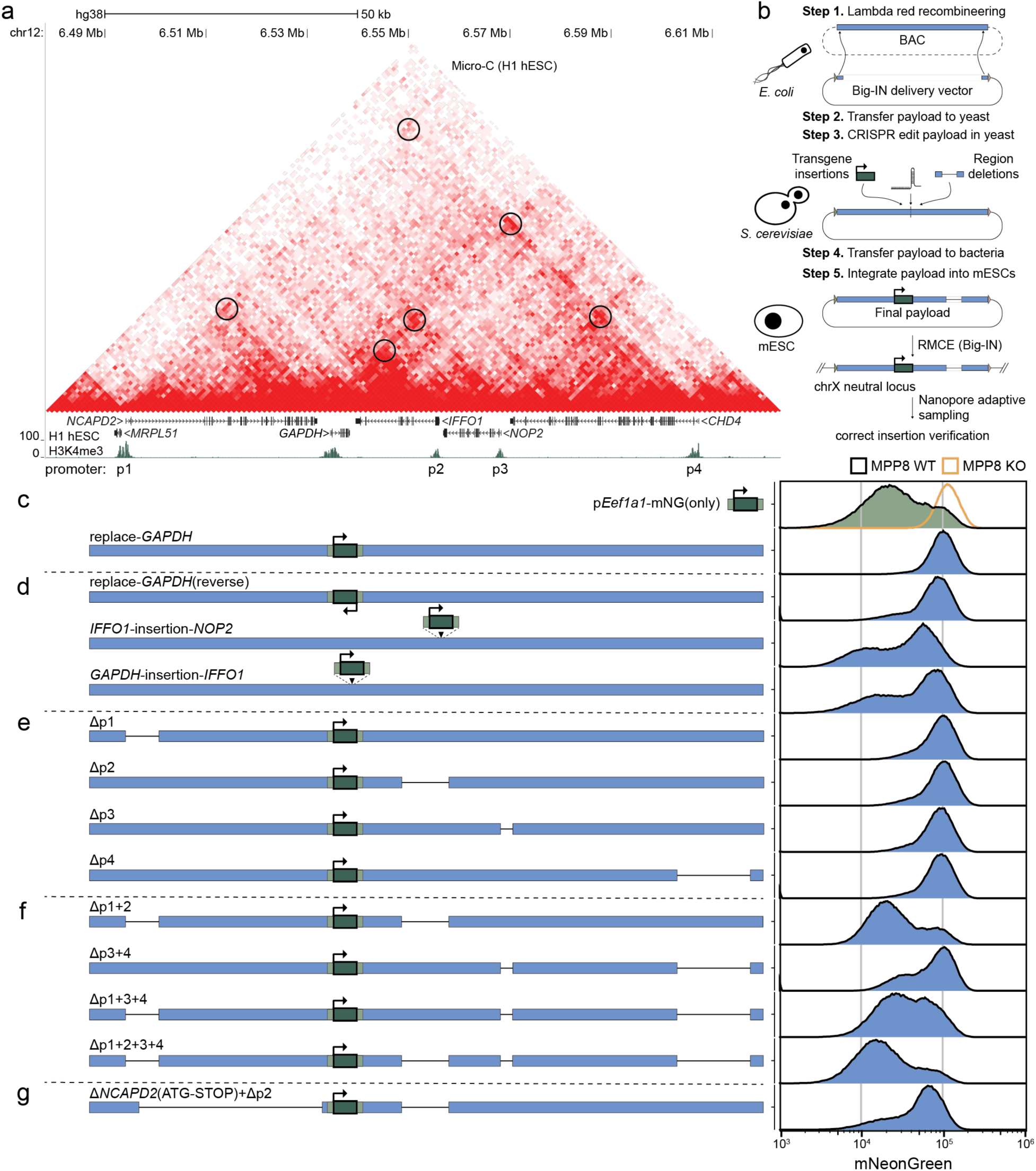
An ectopic housekeeping locus confers HUSH resistance at a sensitive locus. **(a)** The human *GAPDH* locus (chr12, hg38). Micro-C contact map from H1 hESCs (preprocessed dataset from 4D nucleome 4DNFI2TK7L2F)^60^, with circles marking promoter–promoter contacts spanning the domain. Below: gene annotations and H3K4me3 ChIP-seq coverage. Four promoters are labeled by distance from the transgene insertion site within the assembled locus: p1, the divergent *MRPL51*–*NCAPD2* promoter; p2, *IFFO1*; p3, *NOP2*; p4, *CHD4*. **(b)** Assembly and delivery of the synthetic locus. A 132 kb BAC segment spanning the *GAPDH* locus was assembled into a Big-IN delivery vector by lambda Red recombineering in *E. coli*. It was then transferred to *S. cerevisiae* for further edits using CRISPR/Cas9 editing (CREEPY^44^). Completed assemblies were returned to bacteria and plasmid was integrated into the chrX neutral locus (HUSH-sensitive) using Big-IN. Correct integration was verified by nanopore adaptive sampling. **(c–g)** Payload schematics (left) and mNeonGreen expression by flow cytometry (right). All schematics are drawn on the same scale as (a). Blue bars represent the *GAPDH* locus sequence, with gaps indicating deletions. The green box is the p*Eef1a1*-mNG transgene. All payloads were integrated at the chrX neutral locus. **(c)** The naked transgene (as in Figure 1d) at the neutral locus, in MPP8 wild-type (black outline) and MPP8 knockout (orange outline) cells, compared with the transgene replacing *GAPDH* within the intact locus (replace-*GAPDH*). The cluster restores expression to the level seen upon MPP8 knockout. **(d)** Effect of transgene position and orientation. Reversing the transgene at the *GAPDH* position has no effect, whereas inserting it between *IFFO1* and *NOP2*, or adjacent to *GAPDH* rather than in its place, reduces expression. **(e)** Single promoter deletions. Removing any one promoter does not appreciably alter expression. **(f)** Combined promoter deletions. Removing the two promoters flanking the transgene (Δp1+2) produces silencing comparable to removing all four, whereas removing the distal pair (Δp3+4) has a smaller effect. Retaining only the proximal p2 (Δp1+3+4) confers more protection than retaining only the two distal promoters. **(g)** Deletion of the *NCAPD2* open reading frame from start to stop codon, retaining its promoter, first intron and terminator, in a Δp2 background.

We used a synthetic genomics approach to construct the *GAPDH* locus and insert it into the HUSH-sensitive chrX neutral locus in mESCs (Figure 5b). First, a 132 kb bacterial artificial chromosome (BAC) segment containing the *GAPDH* locus was assembled into a Big-IN delivery backbone using lambda Red recombineering^43^. We then transferred the BAC to yeast and used CRISPR/Cas9 editing (CREEPY^44^) to replace the *GAPDH* gene, promoter, and termination sequences with the p*Eef1a1*-mNeonGreen transgene described in Figure 1d. We reasoned that the *GAPDH* position would be the most protective in the domain because *GAPDH* is the most highly expressed gene in the cluster (Figure S8a). With the resulting payload, called “replace-*GAPDH*,” we overwrote the landing pad at the neutral locus using Big-IN^38^. Correct integration was confirmed by nanopore adaptive sampling (Figure S9). Whereas the transgene alone was strongly silenced at this locus, replace-*GAPDH* showed uniformly high expression (Figure 5c; measurement for all clones in Figure S10). Its expression was similar to that of the naked transgene in MPP8 knockout cells, indicating that this housekeeping gene cluster is sufficient to convert a HUSH-sensitive site into a protected one.

Protection depended on transgene placement within the engineered *GAPDH* locus. Reversing transgene orientation at the *GAPDH* position had little effect, indicating that protection is largely orientation-independent (Figure 5d). However, placing the transgene ∼20 kb from *GAPDH*, between *IFFO1* and *NOP2*, produced substantial silencing, as did inserting it immediately adjacent to *GAPDH* rather than in its place. We observed the same when the transgene was placed next to *Eef1a1* within its native locus rather than replacing it (Figure S11). Proximal highly expressed transcription units therefore appear to interfere with one another, possibly through transcriptional interference or accumulated supercoiling^45–47^.

To determine which locus features confer protection against HUSH we deleted sets of promoters within the *GAPDH* locus. Promoters are numbered by distance from the transgene: p1 (the divergent *MRPL51*-*NCAPD2* promoter) and p2 (*IFFO1*) immediately flank the transgene, and p3 (*NOP2*) and p4 (*CHD4*) are more distal. Deleting any one promoter did not appreciably change expression patterns, indicating that no promoter was individually required (Figure 5e). Combined deletions were more consequential (Figure 5f). Removing the two flanking promoters (Δp1+2) produced silencing comparable to removing all four (Δp1+2+3+4) and to the naked transgene. Removing only the distal pair (Δp3+4) caused less silencing. Notably, retaining only the proximal p2 (Δp1+3+4) gave more protection than retaining only the two distal promoters (Δp1+2), despite one fewer promoter remaining. *IFFO1* (p2) is expressed at a lower level than *CHD4* (p4) (Figure S8b-c), suggesting that promoter proximity outweighs promoter strength. Protection at the *GAPDH* locus therefore depends chiefly on the two promoters flanking the transgene, and the distal promoters cannot compensate when these are lost.

The *GAPDH* locus confers silencing protection, but at 132 kb it is impractical as a routine vector component. Since open reading frames occupy most of the locus, we asked whether they are required. In a Δp2 background, we deleted the *NCAPD2* ORF from start to stop codon while retaining its promoter, first intron, and terminator. This produced more silencing than Δp2 alone but less than Δp1+2 (Figure 5g). Two explanations align with this finding: the *NCAPD2* gene body contributes to protection independent of its promoter, or placing p1 nearer to the transgene reduces protection, consistent with Figure 5d. Under either explanation, protection depends on more than the promoters themselves, complicating locus minimization.

Finally, we asked whether transcription-rich synthetic loci of other architectures also protect transgenes. We assembled a 77 kb fragment containing the super-enhancer-driven developmental gene *Nanog*, and a 101 kb region containing the single housekeeping gene *HPRT1*. The transgene was placed 2 kb from the −5 kb *Nanog* super-enhancer and 2 kb upstream of the *HPRT1* promoter (Figure S12a-b). Inserted at the neutral locus, both constructs were silenced less than the naked transgene, but more than when the transgene was placed in the *GAPDH* locus (replace-*GAPDH*). Protection is therefore not a property of housekeeping gene clusters specifically.

Together, these synthetic loci demonstrate that proximal transcription, whether from promoters or enhancers, attenuates silencing at a HUSH-sensitive locus in a dose-dependent manner. Protection scaled with the number and proximity of active transcription units, with the full housekeeping cluster outperforming constructs built around a single gene or enhancer. Within a given locus, however, protection was not simply a function of total transcription: the arrangement of transgene and neighboring genes also mattered, with replacement of a central gene conferring more protection than insertion beside it.

### A HUSH-targeted transgene interconverts between bistable expression states with the balance set by genomic context

Having shown that genomic context affects HUSHing, we next asked whether context affects HUSH recruitment, or if a downstream step is more likely to be limiting. A recent report found that most HUSH targets in mESCs are actively transcribed and devoid of H3K9me3^34^. Reanalyzing the MPP8 ChIP-seq dataset from that study extends this finding: MPP8 occupancy scales with transcriptional output across protein-coding genes, such that most overlap an MPP8 peak (Figure S13a). HUSH proteins track with RNAPII^34^, as can be seen at individual loci, where MPP8 and RNAPII are co-enriched near the transcription termination site (TTS) (Figure S13b-d), and in global gene occupancy. RNAPII transcribes all active protein-coding genes, yet peaks are not called at all these genes. This suggests that the number of MPP8-occupied genes is underestimated at low expression, where detection is limited. HUSH occupancy is therefore a general feature of transcribed genes, suggesting HUSH recruitment is unlikely to be the limiting step for silencing.

We next examined how expression from a landing pad transgene, driven by the human EEF1A1 promoter, is distributed across individual cells at loci spanning a range of HUSH sensitivities (locations in Figures 1b-c and S14). Reporter expression converged on two consistent levels, a high and a low state, which were similar across integration sites (Figure 6a). Reporters at loci of intermediate predicted HUSH sensitivity, most notably *Sox2*, resolved into bimodal distributions containing both states (as also seen in Figures 1 and 2, and in other reports^34,41^), whereas reporters at the most HUSH-resistant and sensitive loci were largely unimodal, occupying the high or the low state respectively. Genomic context therefore sets the balance between two defined expression states, a behavior characteristic of a bistable switch^48^ rather than of a graded repressor.

**Figure 6.**
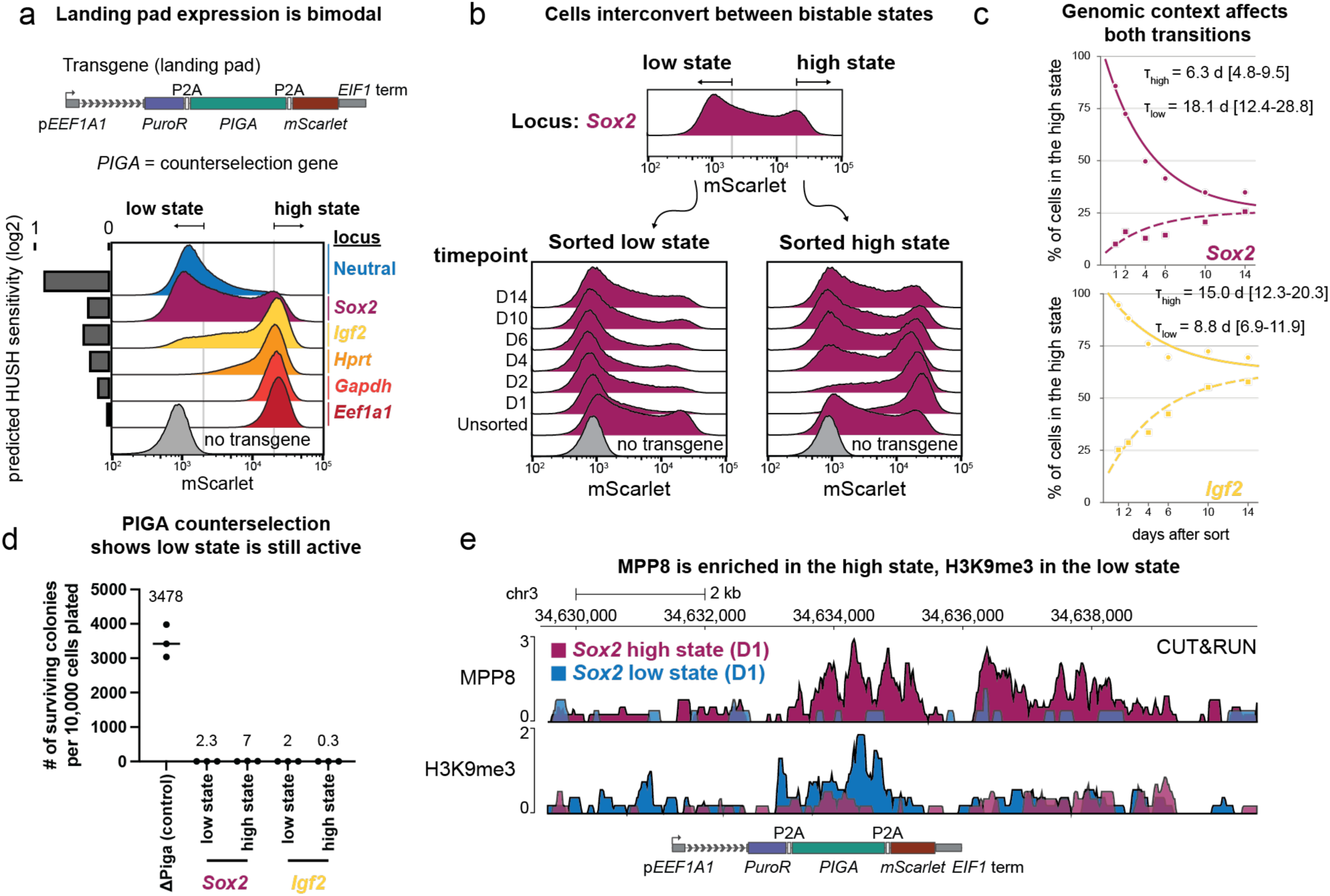
A HUSH-targeted transgene interconverts between two expression states with the balance set by genomic context. **(a)** Top: landing pad transgene structure. Bottom: mScarlet fluorescence for landing pads integrated at six genomic locations with varying predicted HUSH sensitivities, with a no-transgene control. Expression converges on a low and a high state whose positions are similar across integration sites. Loci of intermediate predicted sensitivity resolve into bimodal distributions. **(b)** Cells carrying the transgene at the *Sox2* locus were sorted from the low and high states (gates indicated above) and mScarlet expression was followed for 14 days. Both sorted populations re-established the bimodal distribution of the unsorted population, indicating that the two states are interconverting rather than stably inherited. **(c)** Fraction of cells in the high state over time following sorting from the high state (circles, solid line) or low state (squares, dashed line), at the *Sox2* and *Igf2* loci. Lines are fits of a two-state model. Mean dwell times and 95% CI in each state are indicated. Both dwell times are long relative to the cell cycle, and the two loci differ for both transition rates. **(d)** Proaerolysin counterselection test reveals that the landing pad is expressed in both the high and low state at the *Sox2* and *Igf2* loci. Proaerolysin counterselects against PIGA, which is expressed from the landing pad; only cells lacking transgene expression survive. A total of 10,000 cells were plated from each state following sorting (n=3 replicates) into media containing proaerolysin. **(e)** CUT&RUN signal for MPP8 and H3K9me3 at the transgene in cells sorted from the high (magenta) and low (blue) states at the *Sox2* locus, one day after sorting. At an otherwise identical integration, the high state is enriched for MPP8 but not H3K9me3. The low state shows the reverse enrichment pattern.

To ask whether these states are stably inherited or interconverting, we sorted cells from each state for *Sox2* and *Igf2* transgenes and followed reporter expression over 14 days. Sorted populations from both cell lines re-established a bimodal distribution, suggesting that the two states interconvert and are bistable (Figure 6b; Figure S15a). Fitting a two-state model to these relaxation trajectories yielded mean dwell times of ∼6 days in the high state and ∼18 days in the low state at *Sox2*, compared with ∼15 days and ∼9 days at *Igf2* (Figure 6c). A model in which only one transition varies between loci was rejected in favor of one in which both do (likelihood ratio test, p = 6×10^−5^ across analysis settings). Genomic context therefore acts on both transitions for these two reporters. The *Sox2* locus is more HUSH-prone than the *Igf2* locus, meaning that the transgene enters the low state more rapidly and remains in that state longer. Both dwell times are long relative to the cell cycle, indicating that switching in either direction is a rare event per division.

The low state retains detectable expression. When cells from the sorted low states for *Sox2* and *Igf2* lines were treated with proaerolysin, which counterselects against cells expressing *PIGA* from the landing pad, almost no cells survived. This suggests that PIGA is still expressed to some extent (Figure 6d). PIGA can take ∼7 days to clear once the gene is removed^38^. However, both low-state dwell times are far longer than that. Were the low state transcriptionally silent, most cells would have become PIGA-negative before counterselection and survived. Transgenes in the low state are therefore expressed at a non-zero level.

To determine what distinguishes these two states at the chromatin level, we performed CUT&RUN on cells sorted from the high and low states of reporters at the *Sox2* and *Igf2* loci. At otherwise identical integrations, the high states were enriched for MPP8 but not H3K9me3, whereas the low states showed the reverse (Figure 6e; Figure S15b for *Igf2*). MPP8 occupancy was most prominent in the reporter terminator region, consistent with previous findings^34^, and H3K9me3 was clearer over the gene body. HUSH is therefore high at the reporter during expression and low or undetectable once it is repressed, confirming at a single locus the dissociation between occupancy and silencing seen genome-wide.

## Discussion

Here we show that HUSHing is controlled by gene structure and chromatin environment (Figures 1 and 2). A HUSH-resistant locus buffers gene-intrinsic silencing so that weak HUSH substrates, such as transgenes containing introns, are protected almost completely. Stronger substrates exceed this buffering capacity and are silenced, though to a lesser extent than at a sensitive locus. Measuring HUSH sensitivity genome-wide, we find that degrading HUSH largely abolishes the relationship between reporter expression and chromatin context (Figure 3). Two chromatin inputs predict HUSH sensitivity: local H3K9me3 is HUSH-sensitizing, and regional transcription is protective (Figure 4). Transcription-rich loci are sufficient to prevent HUSHing: transplanting a housekeeping gene cluster into a sensitive locus confers protection, and that protection depends on the activity of the flanking promoters (Figure 5). Finally, a HUSH-targeted transgene occupies two interconverting, bistable expression states, with genomic context setting the fraction of cells in each state (Figure 6).

Our results help to answer our original question: why do housekeeping promoter transgenes silence whereas native housekeeping genes do not? Housekeeping genes combine transcription-rich loci and native gene structures (e.g., introns, short exons, strong terminator regions), both of which protect against HUSHing. Whether housekeeping gene clusters evolved to prevent inadvertent HUSHing remains unknown; however, this idea is intriguing considering that several housekeeping genes are intronless, which is expected to make them HUSH targets. Measuring HUSH sensitivity for native housekeeping genes inserted in various genomic contexts would provide insight into this question.

These results also reframe the chromatin position effect. Increased reporter expression near active chromatin has been described as a boost in transcription^30,42,49,50^. Our data suggest an inversion of this logic for the *Eef1a1* promoter transgene tested, for which active chromatin principally acts by preventing repression. Additionally, earlier work established that reporters at some H3K9me3-marked regions are HUSHed^32^. Our findings argue that HUSH impacts a much broader swath of the genome, as degrading HUSH largely ‘flattens’ the genome with respect to the transgene tested. We cannot generalize these findings to other cell types, in which other repression mechanisms like CpG methylation may be more important, or to other promoters, which vary in terms of HUSH sensitivity and response to chromatin.

How does genomic context affect HUSHing? HUSH is ubiquitous at active genes, suggesting that its recruitment is not the limiting step^34^. Most endogenous genes are probably too weak as HUSH substrates to trigger silencing. For stronger substrates, such as transgenes, the likely limiting steps are recruitment of downstream effectors including SETDB1 and MORC2, and/or the establishment of compacted, H3K9me3-marked chromatin. Regional transcription centers might act upon these steps by forming 3D contacts, thereby increasing the concentrations of transcription-associated proteins. These proteins could reduce PPHLN1 engagement of the nascent transcript, as has been proposed for splicing factor protection of transcripts^31^, or interfere with interactions between the HUSH complex and repression effectors, including SETDB1 and MORC2. Transcription-associated proteins might also prevent the establishment of repressed chromatin through H3K9 acetylation or demethylation, transcription-coupled nucleosome exchange, and inhibition of SETDB1 by flanking H3K4 methylation^51,52^. H3K9me3 might act on the same steps, but in the opposite direction. The short-range effect of H3K9me3-marked chromatin argues that it acts through the mark itself, which provides a favorable template for HUSH repression. This could occur through increased competition against acetylation or through binding to the MPP8 chromodomain^53,54^. These regions might also act as a local source of bound silencing factors. Measuring SETDB1 and MORC2 occupancy at a medium HUSH substrate that is fully buffered by its locus will determine whether chromatin acts upstream or downstream of effector recruitment.

Each of these possibilities describes a competition between activation and repression, explaining the effects of transgene structure and chromatin context through a single mechanistic lens. Both affect the balance between establishment and erasure of repressive chromatin. This idea can be represented with a plane in which the transgene’s structure determines how strongly HUSH targets it for repression, and chromatin context determines the threshold at which that targeting produces repression (Figure 7). Activating competition from a transcription-rich locus overwhelms the repressive competition encoded by weak HUSH substrates, but not by strong ones. Conversely, proximal H3K9me3 lowers the threshold at which a given substrate is silenced. Two of our experimental designs span this plane in orthogonal directions: varying transgene structure at two loci (Figure 2) and placing a single transgene across many loci (Figure 3). The two designs may therefore offer complementary views of one surface rather than measuring separate phenomena.

**Figure 7.**
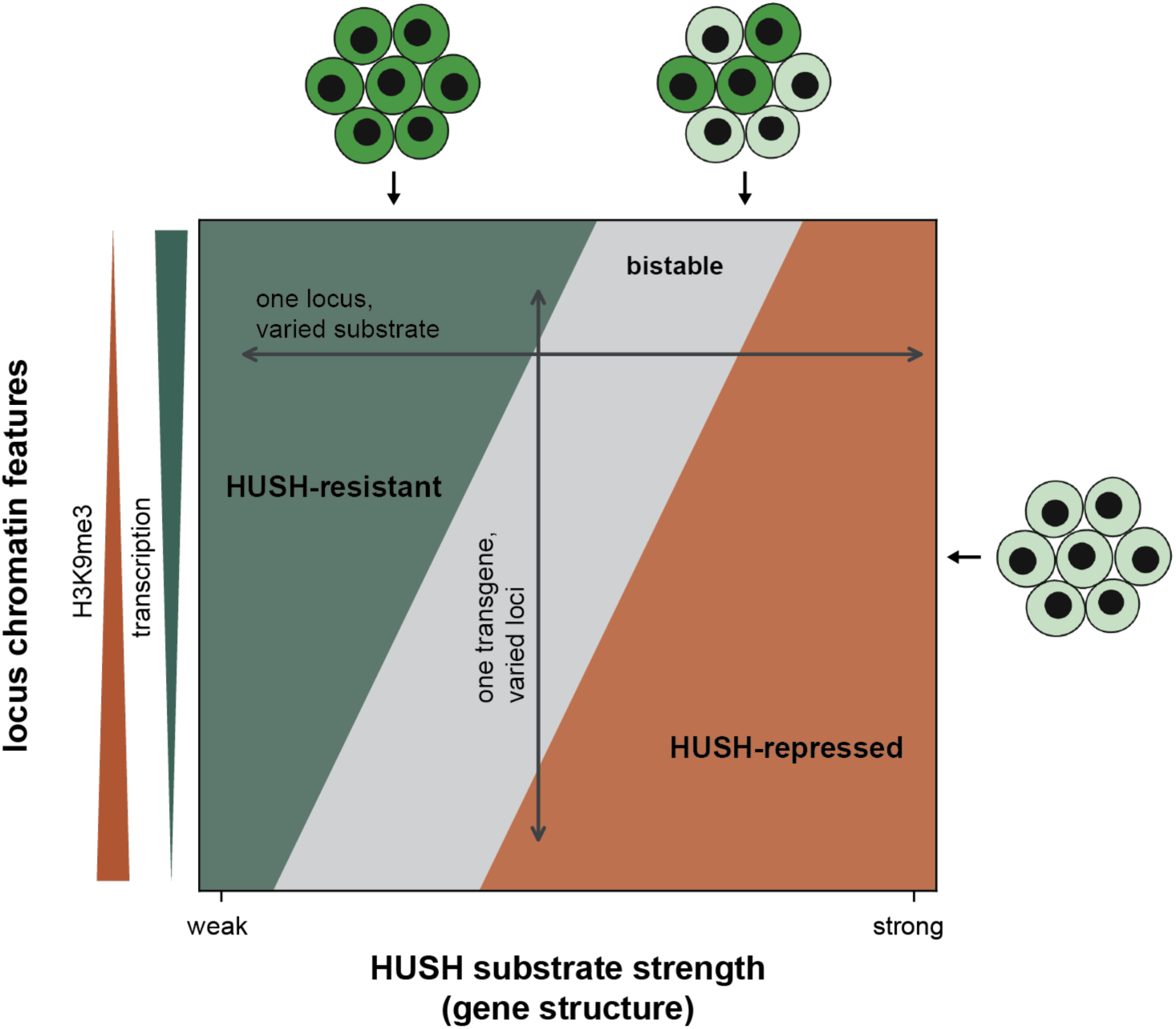
Proposed model for how chromatin context and gene structure affect HUSHing. A transgene is HUSHed when the repressive input encoded by the gene structure exceeds the activating input supplied by its chromatin environment. On the chromatin level, locus transcription increases HUSH resistance and H3K9me3 increases HUSH sensitivity (wedges). When repressive and activating inputs are similar, expression is bistable. The two experimental designs used in this study are shown as lines through this schematic: varying genomic context with a fixed transgene (vertical) and varying the transgene at a fixed locus (horizontal). This schematic is qualitative.

When activating and repressive competition are similar, as indicated by the gray center region in Figure 7, transgene expression is bistable (as seen in Figure 6). HUSHing is sustained by low levels of transcription^31,34^, providing a potential explanation for the bimodality and long state dwell times observed for transgenes at the *Sox2* and *Igf2* loci. Both loci are relatively transcription-poor, suggesting that the transcription machinery recruited to the transgene promoter may be the major source of activating competition. Once repressive chromatin is established, recruitment of activators directly to the promoter is reduced. Importantly, transgene transcription continues at a low level, providing substrate for continual HUSH repression. By this model, in the low state, repressive competition remains the same or increases, while activating competition decreases.

Reactivation might occur if the repressive chromatin fails to be reestablished following DNA replication. H3K9me3 is diluted at each replication fork and can take multiple cell generations to be restored, a vulnerability that might permit occasional reactivation^55,56^. The same transcription-coupled inputs that impede establishment of the repressed state might also destabilize it once established, consistent with our finding that genomic context acts on both transitions (Figure 6). Conversely, at highly active loci, transcription centers near the transgene provide continual activating competition, thereby preventing or rapidly destabilizing the HUSHed state and producing a unimodal expression pattern. One caveat is that we did not detect MPP8 binding at the transgene in the low expression state. MPP8 occupancy appears to be correlated with transcription, so this could reflect a detection limit.

Although our data are consistent with a competition model, the model remains speculative. Establishing this model will require identification of the proteins involved. This could be achieved by recruiting various proteins, such as acetyltransferases, to HUSHed transgenes. Additionally, the mode of transferring these activators to the gene, whether through 3D contacts or linear spreading, needs to be identified. Other features of nuclear organization may also contribute. Proximity to nuclear speckles is of particular interest given HUSH’s coupling to the cleavage and polyadenylation machinery^57,58^.

Finally, our results have practical implications for transgene design and genomic safe harbor choice. First, proper transgene design is essential because no integration site will rescue a sufficiently strong HUSH target. Two useful features to include are introns, as has been reported^18,31^, and an efficient terminator. We found that a transgene with the common SV40 terminator silenced far more than one with the *Eef1a1* terminator (Figure 2b). Additionally, although we did not test them here, our results are consistent with the use of ubiquitous chromatin opening elements (UCOEs) in transgene cassettes. These elements are derived from housekeeping promoters^59^, suggesting that UCOEs might buffer against HUSH. Second, contrary to criteria stipulating that insertions should be >50 kb from the closest gene^14,15^, transgenes should be inserted in transcription- and gene-rich loci. Our *GAPDH* locus dissection suggests that while an active locus is broadly protective, the exact location within the locus matters for optimal protection. The most protective option appears to be overwriting a highly expressed gene and using its regulatory elements, as we demonstrate at *Eef1a1*, thereby benefiting from that gene’s protective locus structure. This disruptive approach has obvious drawbacks for sensitive applications, such as therapeutic cell engineering, making it valuable to identify maximally active yet non-invasive loci. For this reason, we nominate seven candidate HUSH-resistant loci (HRLs) following criteria described in Figure S16.

## Supplementary Figures

**Figure S1.**
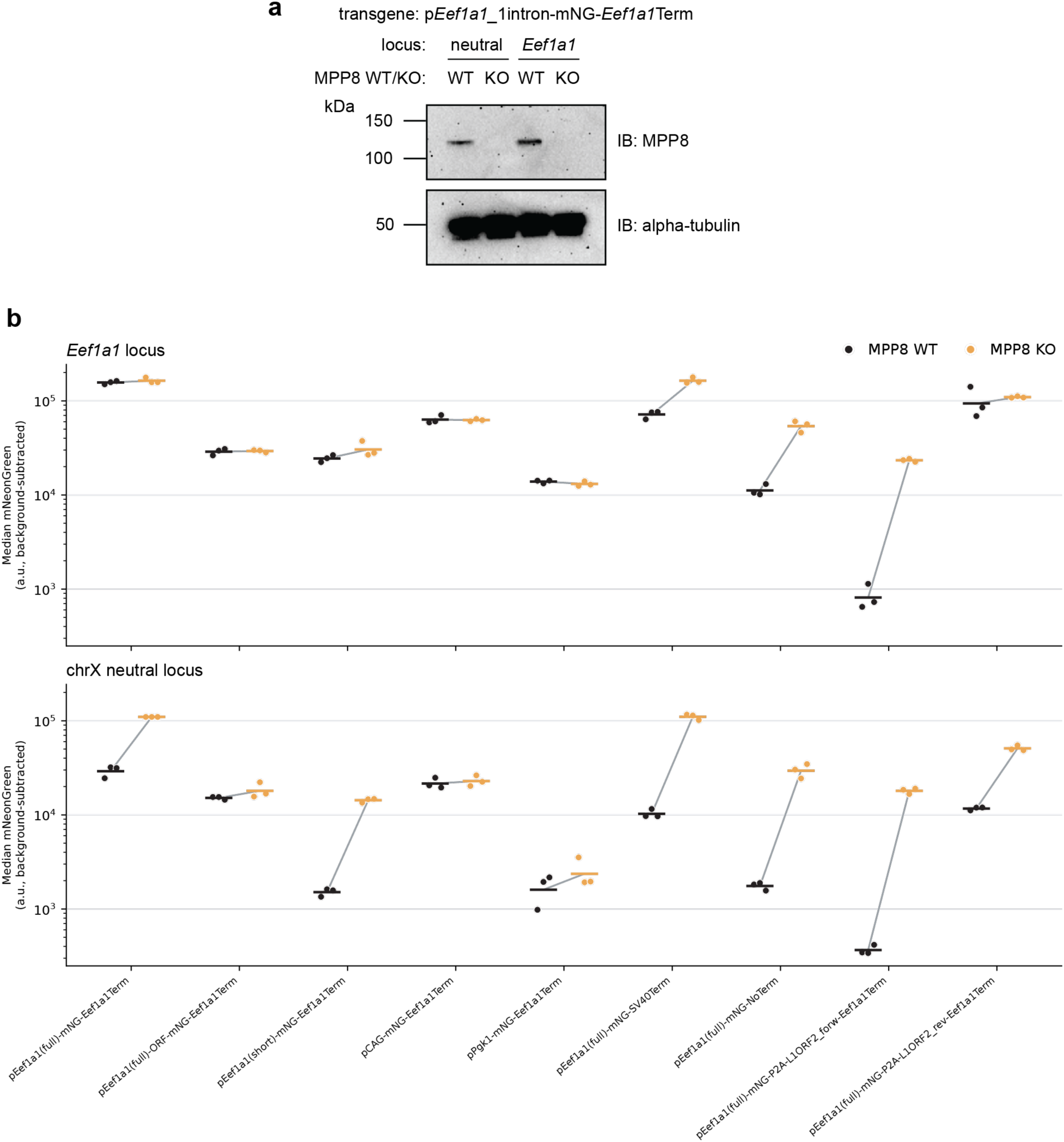
MPP8 knockout validation and quantification of transgene silencing at the neutral and *Eef1a1* loci. **(a)** Immunoblot for MPP8 in MPP8 WT and KO clones carrying p*Eef1a1*_1intron-mNG-*Eef1a1*Term at the neutral locus and at the *Eef1a1* locus (as in Figure 1d). Alpha-tubulin is shown as a loading control. MPP8 and alpha-tubulin are imaged with the same exposure times. **(b)** Median background-subtracted mNeonGreen intensity for transgene variants integrated at the *Eef1a1* locus (top) and the chrX neutral locus (bottom), in MPP8 WT (black) and MPP8 KO (orange) backgrounds. Points represent independent clones (n=3 per condition). Bars indicate medians. Lines connect WT and KO medians for each variant. At the neutral locus, most variants show substantial MPP8-dependent silencing, whereas at *Eef1a1* the same variants are largely unaffected, with the magnitude of the difference depending on transgene composition. These data provide the clone-level quantification underlying the representative histograms in Figure 2.

**Figure S2.**
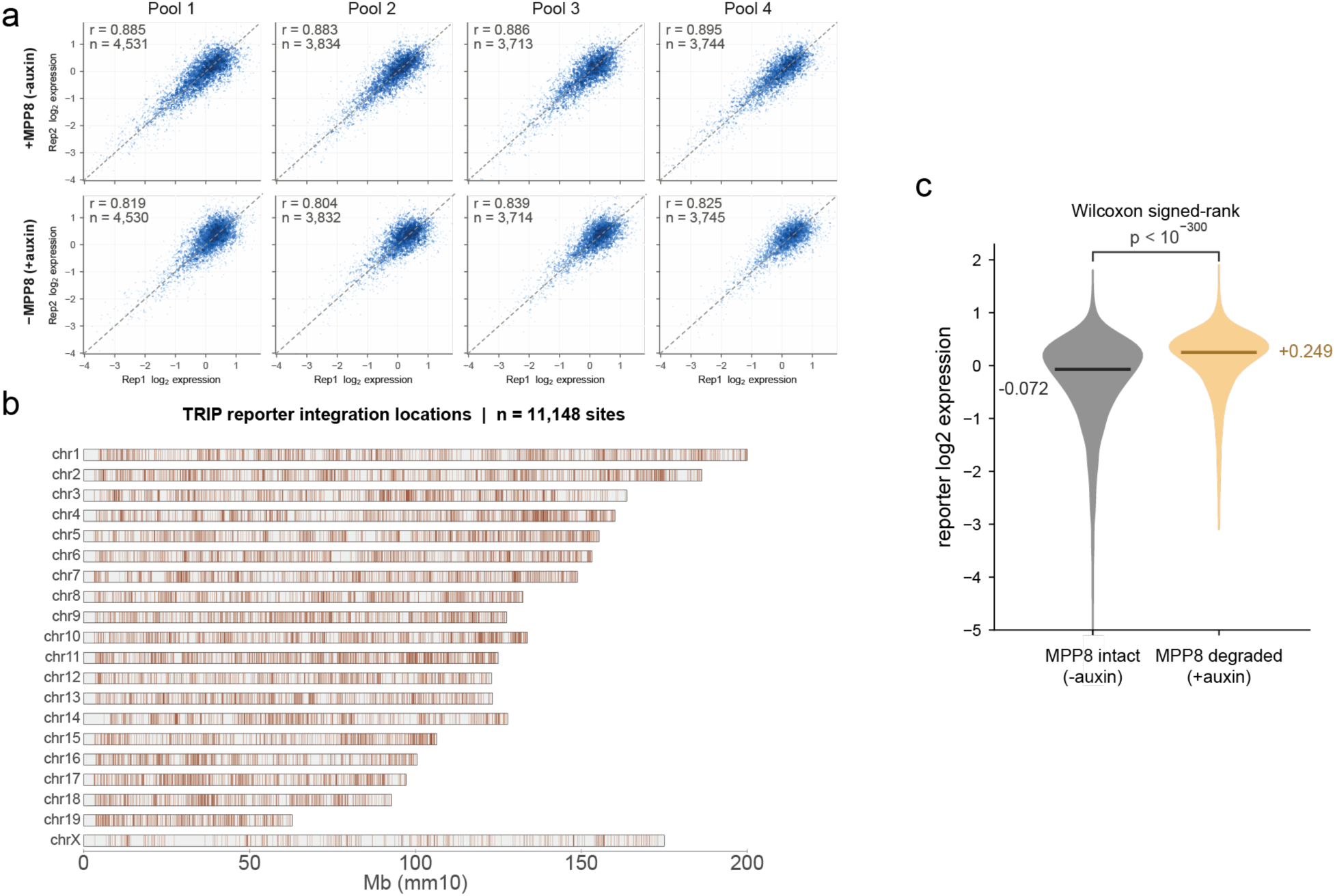
Genome-wide reporter assay reproducibility, integration site distribution and the global effect of HUSH degradation. **(a)** Replicate correlation of reporter expression for each of four independent pools with MPP8 intact (−auxin, top) and MPP8 degraded (+auxin, bottom). Pearson correlation and the number of reporters recovered in both replicates for each pool are indicated. The dashed line is y = x. **(b)** Genomic distribution of the 11,148 mapped integration sites across mm10 chromosomes (ChrY excluded). **(c)** Reporter expression with MPP8 intact and degraded across all mapped reporters. Bars indicate medians. Degrading MPP8 increased expression globally (Wilcoxon signed-rank, p < 10^-300^).

**Figure S3.**
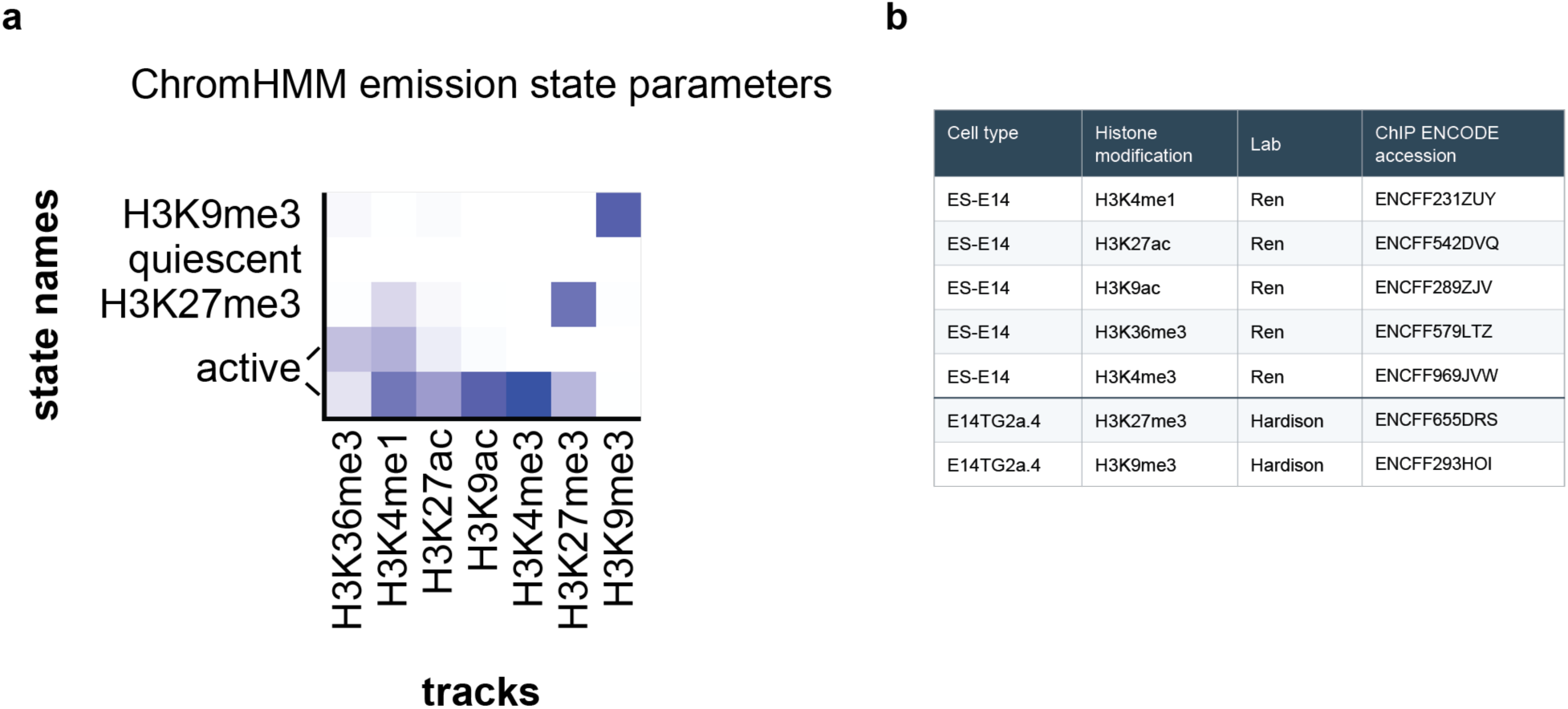
ChromHMM model used for chromatin state annotations. **(a)** Emission states for the five-state ChromHMM model learned from seven histone modification tracks in mESCs. Shading indicates emission probability. Five states were used because a four-state model did not cleanly separate H3K27me3-marked chromatin from active states. Two states are broadly grouped as “active.” The remaining states are named for their defining histone mark or lack thereof (quiescent state). **(b)** ENCODE accessions for the ChIP-seq tracks used.

**Figure S4.**
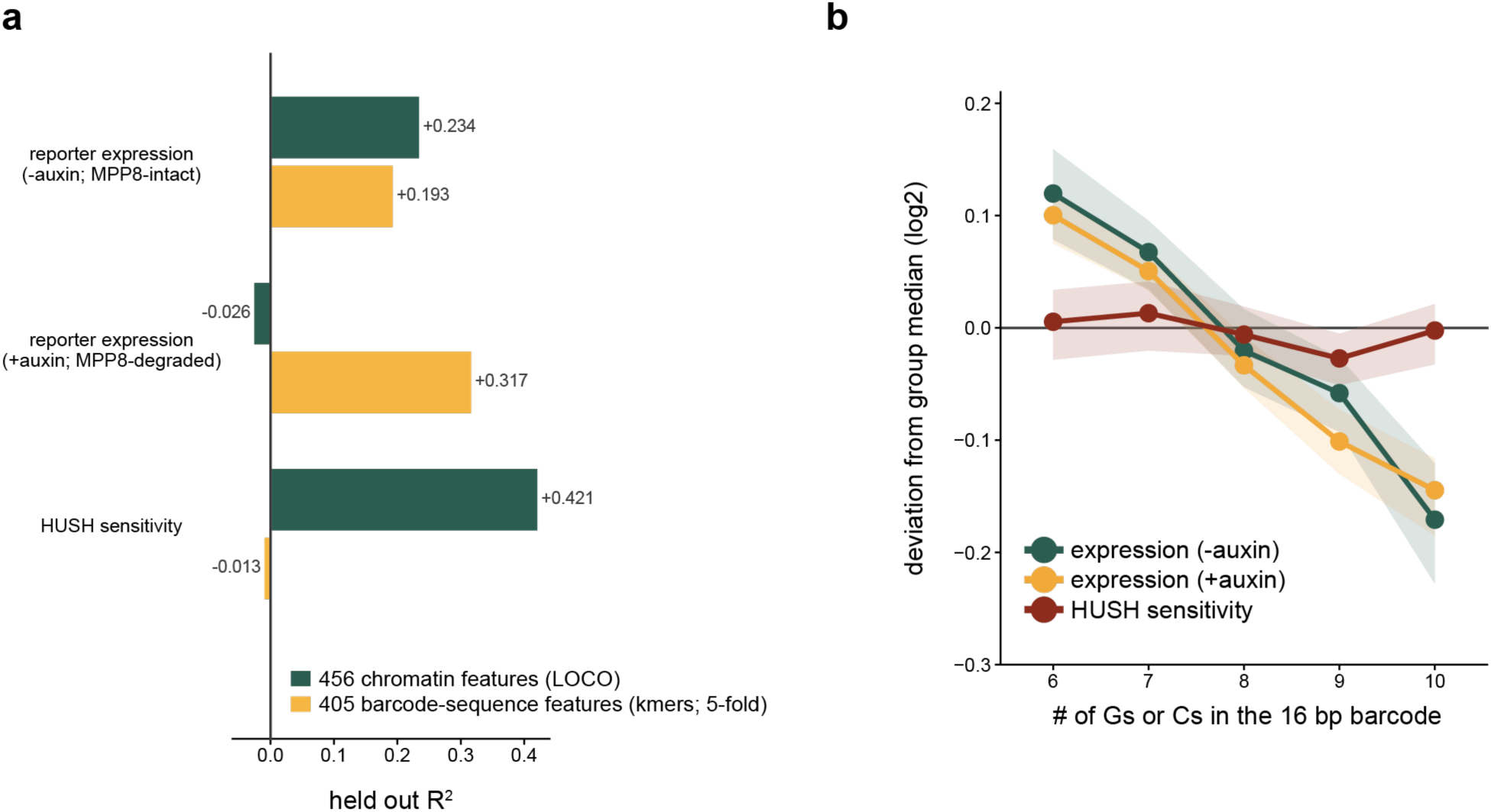
Barcode sequence influences reporter expression but cancels out for HUSH sensitivity. **(a)** Held-out R^2^ for gradient-boosted models predicting reporter expression without auxin (MPP8-intact), expression with auxin (MPP8-degraded), and HUSH sensitivity, from either 456 chromatin features (leave-one-chromosome-out cross-validation) or 405 barcode k-mer features (5-fold cross-validation). Chromatin features have some predictive power for MPP8-intact expression and HUSH sensitivity but carry no information about expression once MPP8 is degraded. Barcode sequence has a major impact on expression predictions; however, it does not impact HUSH sensitivity because it cancels out in the sensitivity calculation (log2(expression +auxin) – log2(expression -auxin)). **(b)** GC content affects reporter expression. This graph shows the median value per GC bin relative to the median across all reporters, as a function of the number of G or C bases in the 16 bp barcode. Shaded bands indicate 95% CI. Expression declines with increasing barcode GC content in both conditions, while HUSH sensitivity is unaffected.

**Figure S5.**
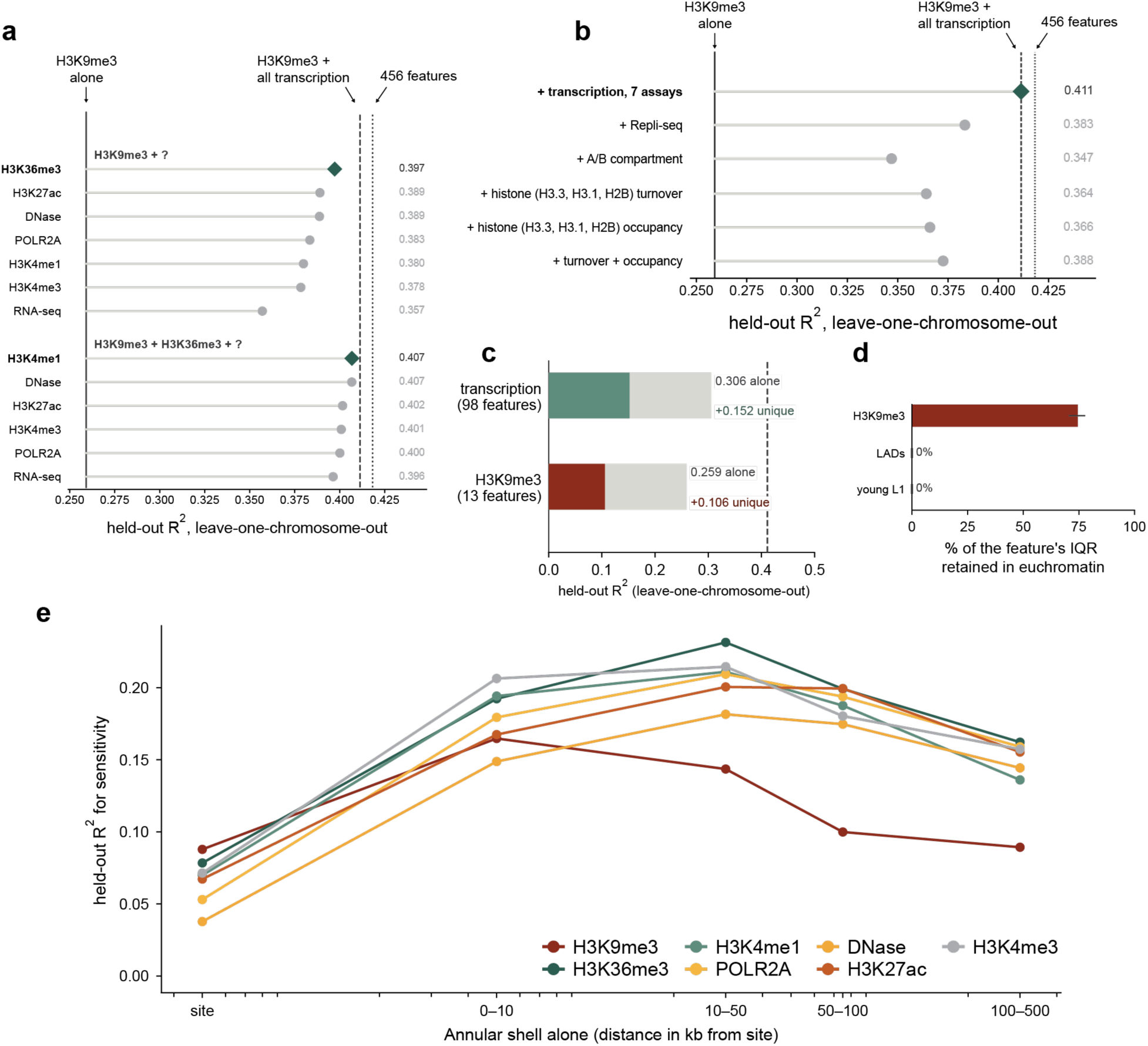
The H3K9me3 and transcription feature classes are partially independent and they act over different distances. **(a)** Forward selection. Starting from H3K9me3 alone, each remaining annotation was added sequentially and scored by held-out R² under leave-one-chromosome-out cross-validation (top). H3K36me3 gave the largest gain (0.397, filled diamond). Repeating the step from H3K9me3 + H3K36me3 (bottom) selected H3K4me1 (0.407). Transcription-associated assays were largely interchangeable at both steps, indicating that they report a single input rather than several. Dashed lines: H3K9me3 with all seven transcription assays (0.411) and the full 456-feature model (0.421). **(b)** Feature groups that could act on HUSH independently of transcription, each added to H3K9me3. None recovered the performance of the transcription assays, including histone turnover and occupancy combined (0.388). **(c)** Variance uniquely attributable to the H3K9me3 and transcription classes. Bar length indicates held-out R^2^ for a class by itself. The colored segment is the loss incurred when the group is removed from the full model. The gray remainder is variance shared with the other input. Neither input is redundant with the other. The dashed line indicates the full model. **(d)** Percentage of features’ interquartile range retained in euchromatin (top quartile in terms of transcription-associated tracks within 100 kb) for H3K9me3, lamina-associated domains and young LINE-1 elements. H3K9me3 peaks occur frequently within otherwise euchromatic regions, whereas LADs and young LINE-1 are excluded from active chromatin. **(e)** Held-out R^2^ for HUSH sensitivity using each annular shell individually. H3K9me3 is most informative at the integration site and within 10 kb and falls away sharply beyond it, whereas the transcription-associated assays peak at 10–50 kb and retain predictive power to 100–500 kb.

**Figure S6.**
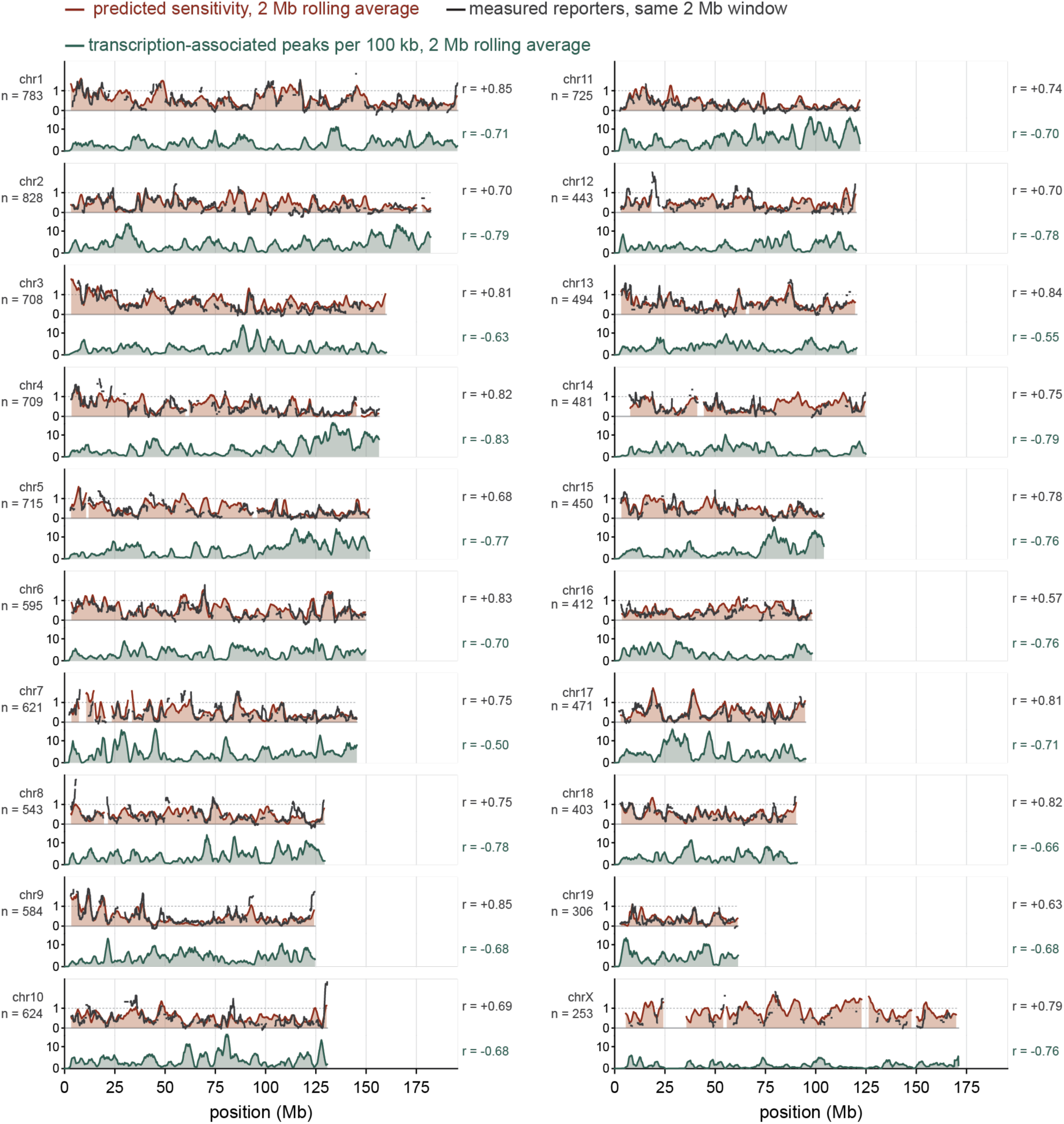
Genome-wide map of HUSH sensitivity. Predicted HUSH sensitivity (red) and measured sensitivity from TRIP reporters (black) are shown as 2 Mb rolling averages across all mm10 chromosomes. Density of transcription-associated peaks per 100 kb is shown below each chromosome (green, same 2 Mb window). Predictions are out-of-fold values from the leave-one-chromosome-out models. For each chromosome, the upper correlation is between predicted and measured sensitivity and the lower is between predicted sensitivity and transcription-associated peak density. N is the number of mapped reporters. Predicted sensitivity tracks measured values (r = 0.57–0.85) and anticorrelates with transcription throughout (r = −0.50 to −0.83). Gaps indicate regions with poor mappability.

**Figure S7.**
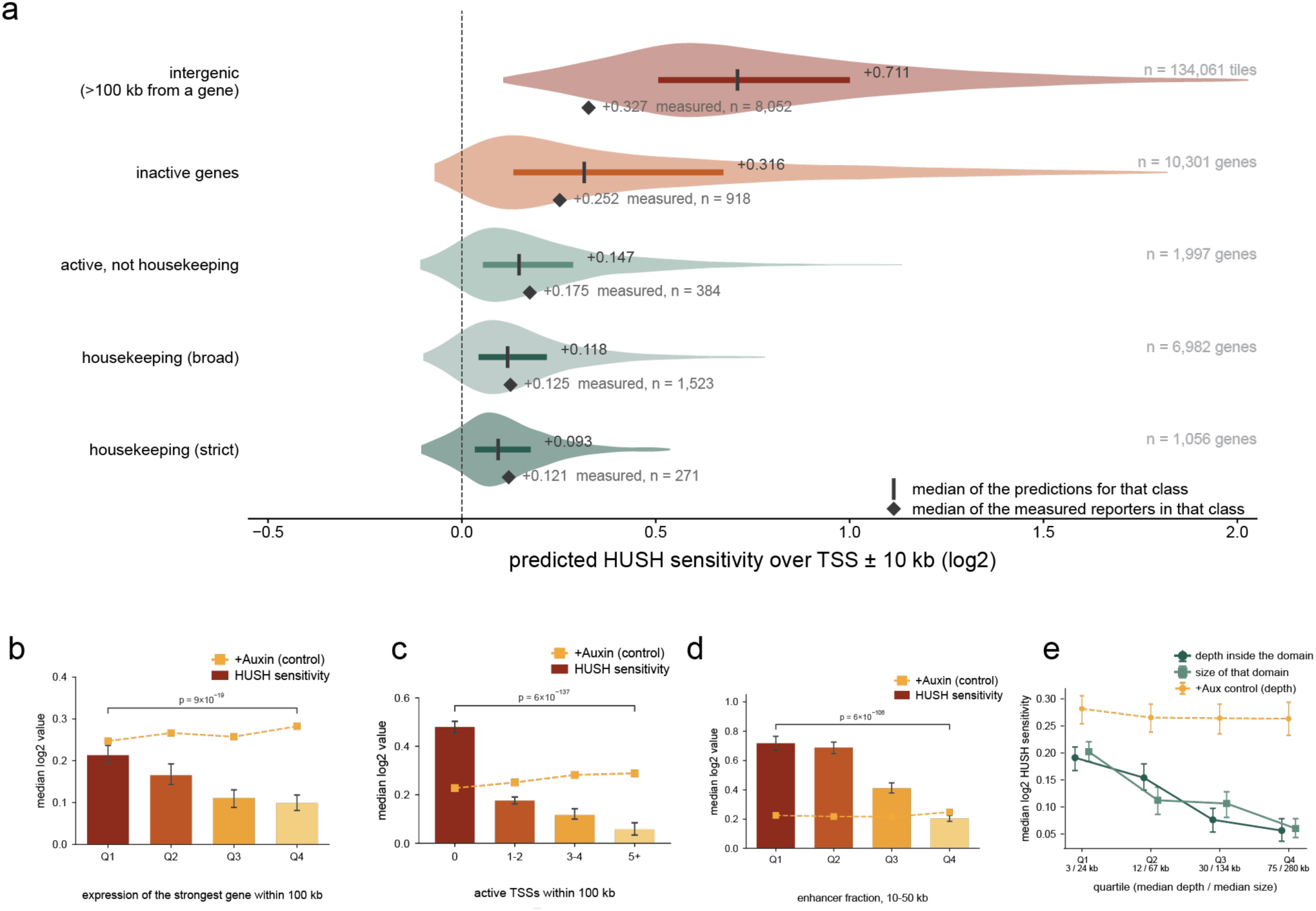
HUSH-resistance is generally associated with transcriptional density. **(a)** Predicted HUSH sensitivity over the TSS ± 10 kb for five classes of genomic region. Violins show the distribution of predictions. Vertical ticks show prediction medians across classes with horizontal bars indicating interquartile range. Diamonds show the median of measured TRIP reporters in that class. Housekeeping gene lists are taken from the following publications: strict^61^ and broad^24^. Predicted and measured values agree closely. Note that intergenic predictions have higher median HUSH sensitivity than measured reporters because few reporters were integrated into heterochromatin. This plot shows that active genes, including housekeeping and non-housekeeping genes, are broadly more protective than inactive genes and intergenic regions. (**b**–**e**) Median measured HUSH sensitivity (red) and expression with MPP8 degraded (+auxin, yellow) for reporters binned by (**b**) expression quartile of the most highly expressed gene within 100 kb, (**c**) number of active TSSs within 100 kb, and (**d**) quartile of enhancer fraction 10–50 kb from the integration site. (**e**) Median HUSH sensitivity by quartile of chromatin domain depth and domain size, with the +auxin control shown for depth. The x-axis gives median depth and median size per quartile. Error bars indicate 95% CI. The p-values compare first and last bins (Mann–Whitney U). These plots show that HUSH sensitivity declines with increasing proximal transcription and with depth within an active domain, while expression with HUSH degraded does not follow the same trend.

**Figure S8.**
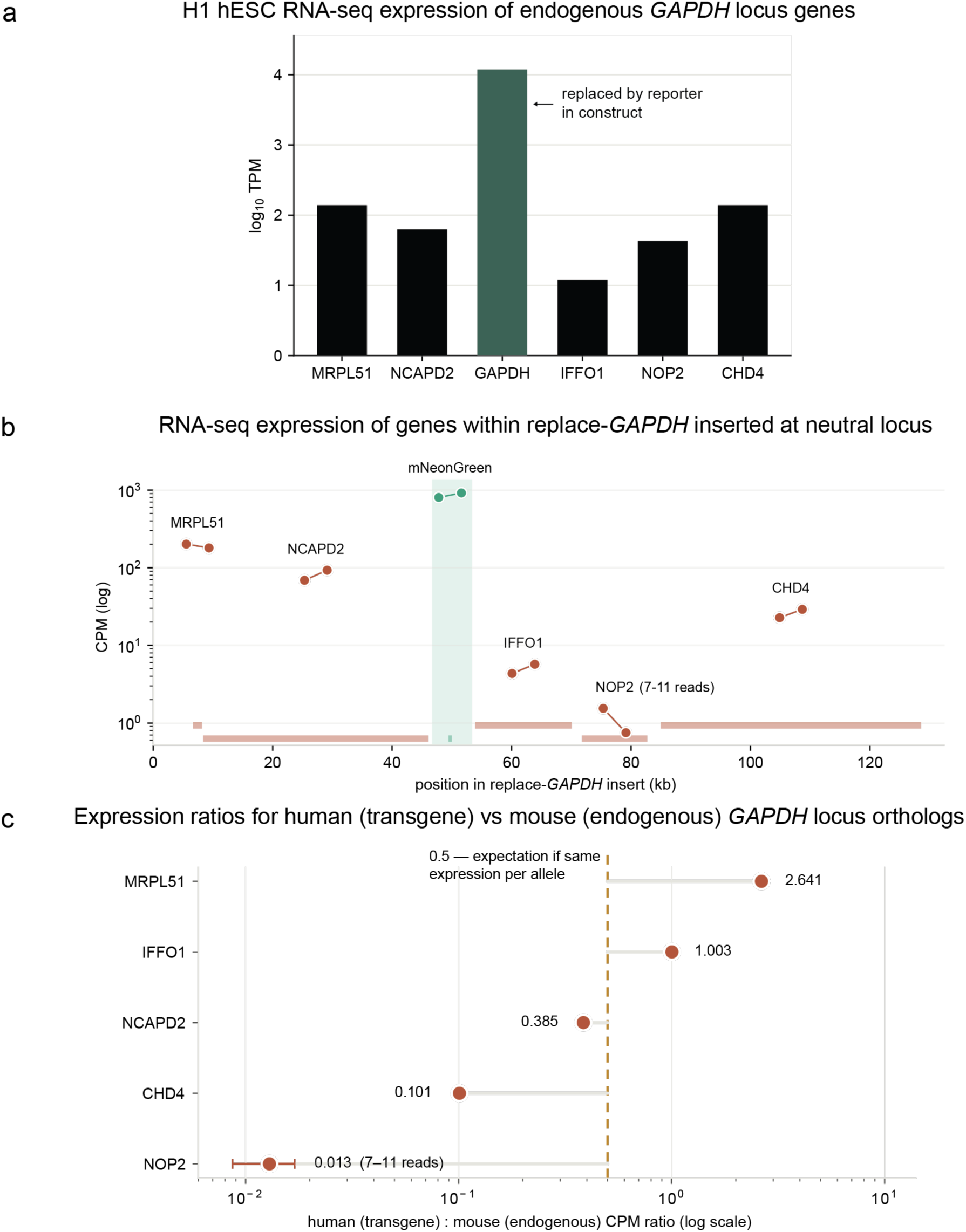
Expression of genes from the replace-*GAPDH* insert in mouse ESCs compared with their native human and mouse counterparts. **(a)** Endogenous expression of the six human genes contained within the *GAPDH* locus in H1 hESCs (log10 TPM; ENCODE file ENCFF497FXX). *GAPDH* is replaced by the reporter cassette in the replace-*GAPDH* insert and is therefore absent from (b, c). **(b)** 3’-end mRNA-seq quantification of expression for genes with the replace-*GAPDH* insert at the neutral locus in mESCs. Two clones were tested. Gene footprints are indicated by rust bars for human genes and a green shaded region for the mNeonGreen reporter. Relative expression levels for each human gene within the insert match the trends seen in hESCs, with the exception of *NOP2*, which is expressed less. **(c)** Human transgene to mouse ortholog CPM ratio (log scale). Points indicate the mean value for two clones. The dashed line at 0.5 shows the ratio expected if expression from one transgene copy matched one of the two endogenous alleles. *MRPL51* (2.64) and *IFFO1* (1.00) exceed this value, *NCAPD2* (0.385) approaches it, and *CHD4* (0.101) and *NOP2* (0.013) fall ∼5- and ∼38-fold below.

**Figure S9.**
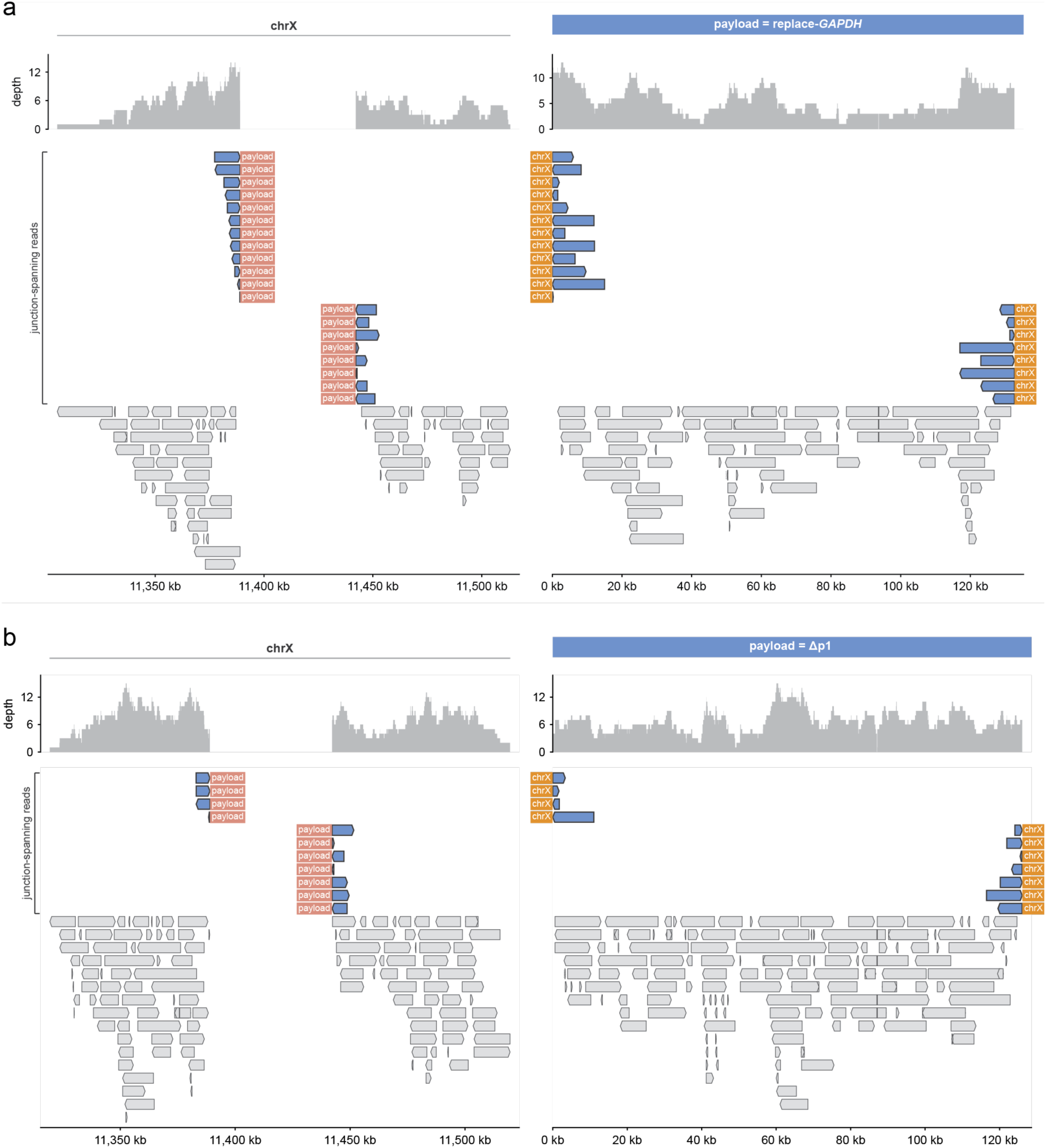
Nanopore adaptive sampling confirms correct integration of synthetic payloads (example plots) Adaptive sampling reads for **(a)** replace-*GAPDH* and (**b**) Δp1 clones (3 clones per payload; representative examples shown here), aligned to the chrX landing pad locus (left) and to the payload reference (right). Top: read depth. Bottom: individual reads. Chimeric junction-spanning reads are labeled and shaded blue. Gray reads align within a single reference. Reads spanning both landing pad junctions and both payload termini confirm single-copy, correctly oriented integration and loss of the intervening chrX sequence.

**Figure S10.**
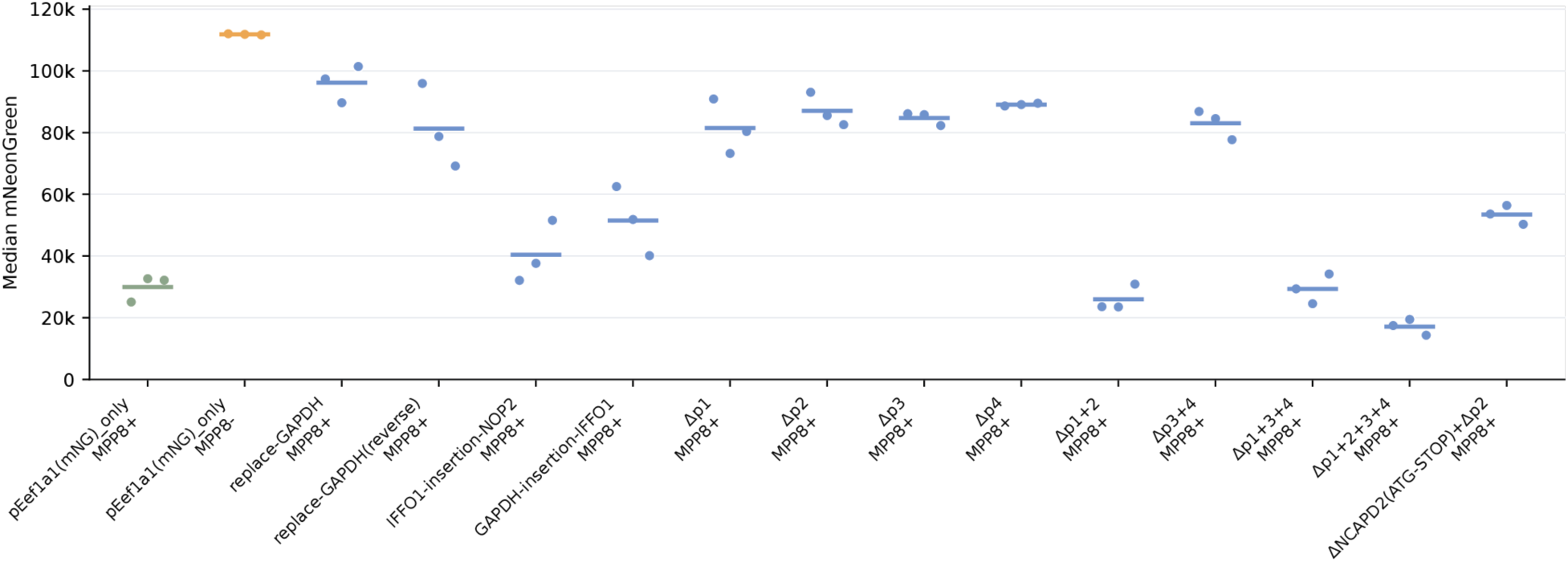
Quantification of synthetic *GAPDH* locus variants integrated at the neutral locus. mNeonGreen fluorescence was measured via flow cytometry for 3 clones per condition. All *GAPDH* locus variants were measured in an MPP8+ background.

**Figure S11.**
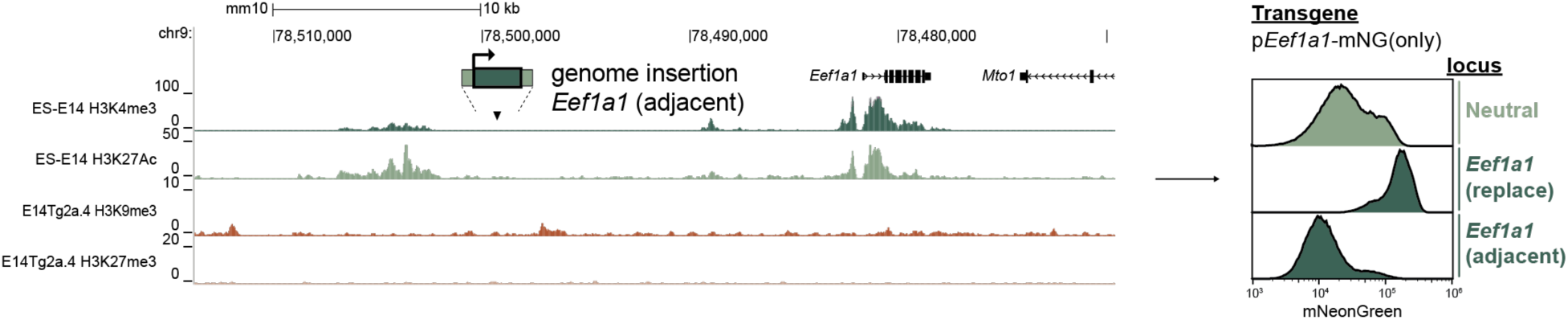
Insertion adjacent to *Eef1a1* confers less protection than replacement. Left: the *Eef1a1* locus (mm10) with H3K4me3, H3K27ac, H3K9me3 and H3K27me3 in mESCs. The transgene was inserted ∼20 kb upstream of *Eef1a1*, leaving the endogenous gene intact. Right: mNeonGreen expression of p*Eef1a1*-mNG(only) at the neutral locus, replacing *Eef1a1*, and adjacent to *Eef1a1*. Adjacent insertion protects less than replacement despite comparable local transcription, consistent with a cost to direct juxtaposition with a highly expressed gene (Figures 5d and 5g).

**Figure S12.**
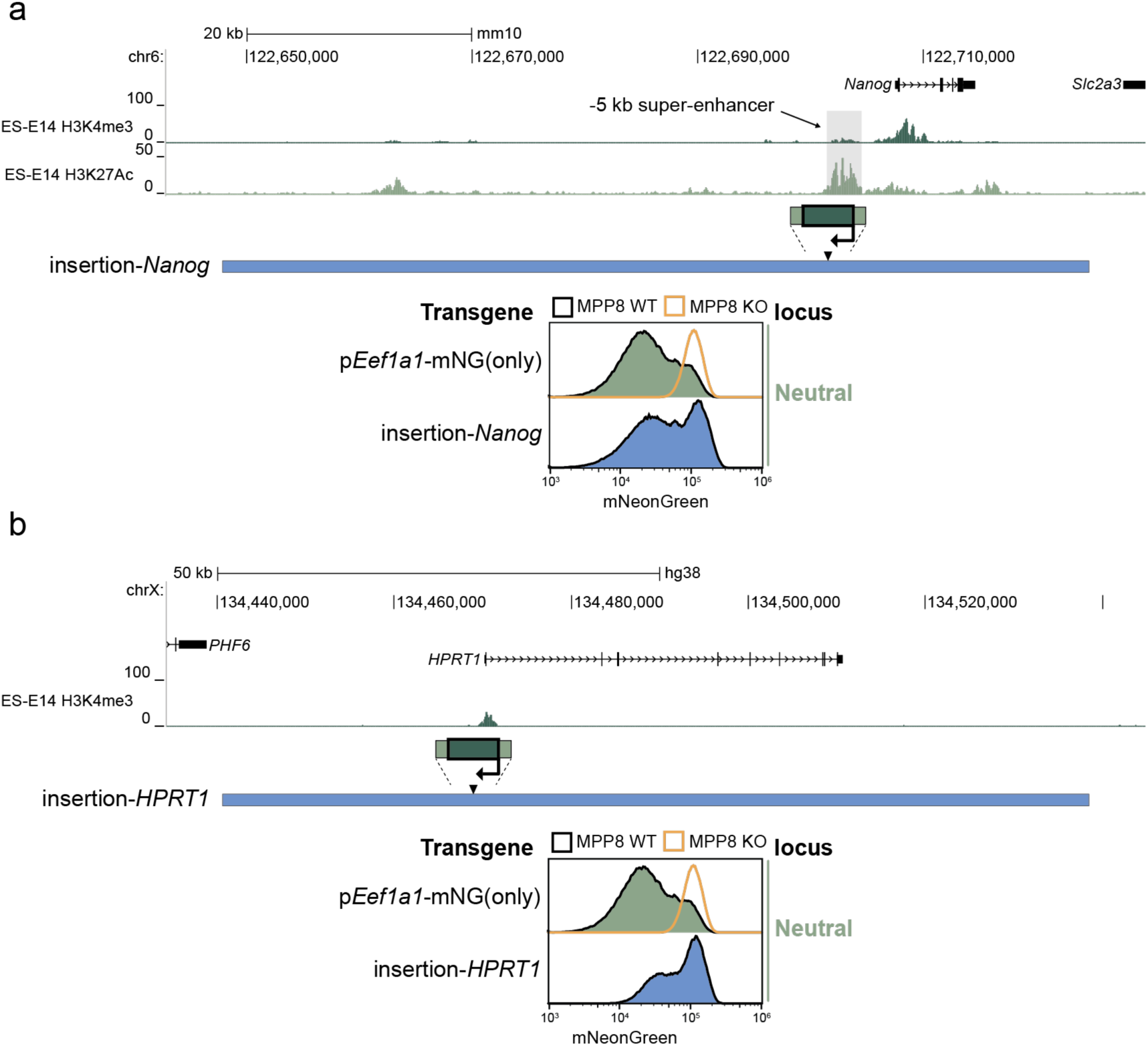
Various synthetic loci protect against HUSH. **(a)** Top: the 77 kb *Nanog* locus (mm10), showing H3K4me3 and H3K27ac in mESCs and the −5 kb super-enhancer (shaded). The transgene was inserted 2 kb from the super-enhancer. Bottom: mNeonGreen expression by flow cytometry for the transgene alone (p*Eef1a1*-mNG(only)) and for insertion-*Nanog*, both at the neutral locus. **(b)** As in **(a)**, for the 101 kb *HPRT1* region (hg38) with H3K4me3 shown and the transgene inserted 2 kb upstream of the *HPRT1* promoter. Both constructs silence less than the transgene alone and more than replace-*GAPDH* (Figure 5), indicating that these architectures confer partial protection.

**Figure S13.**
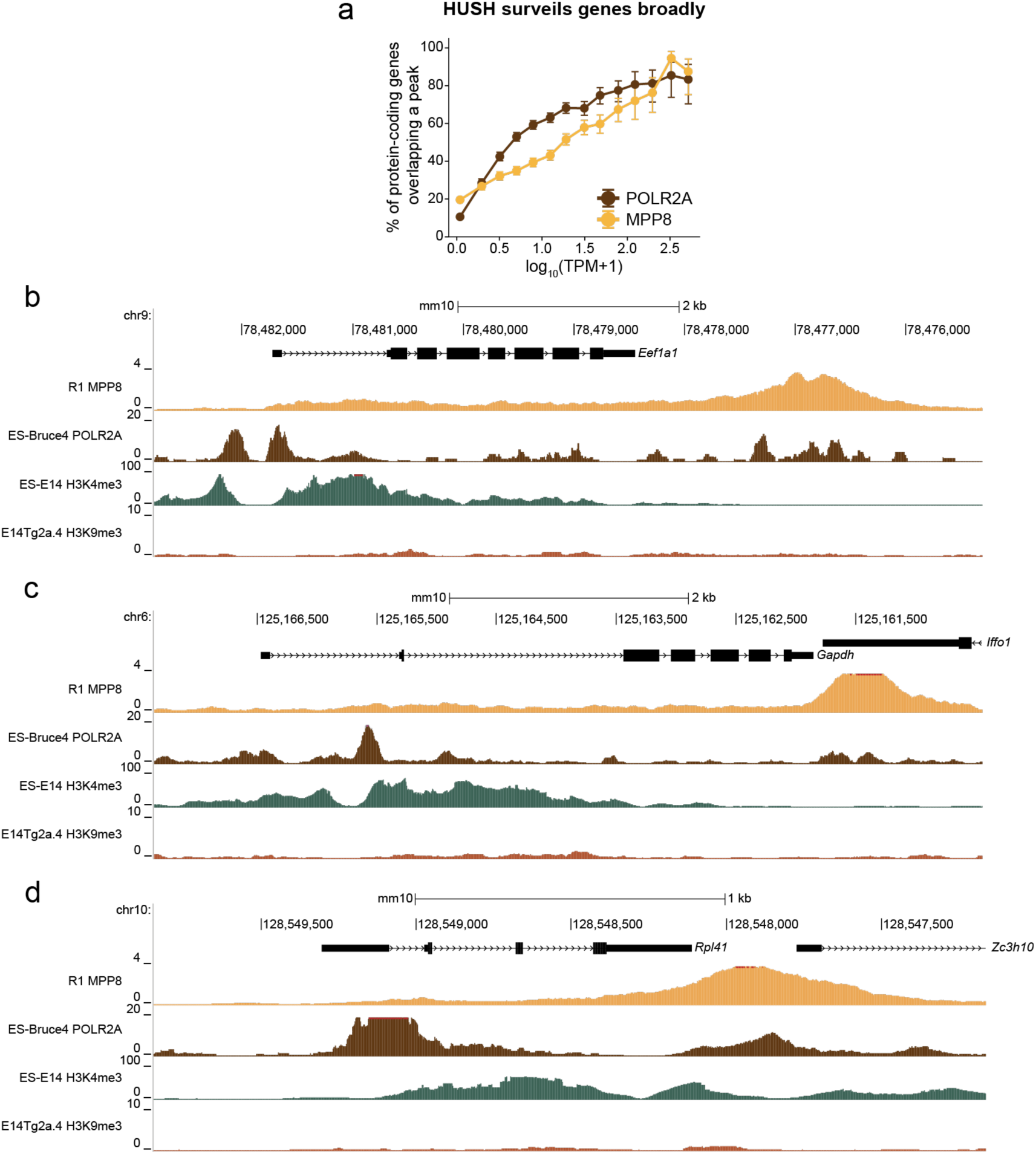
HUSH surveils active genes broadly. **(a)** Fraction of protein-coding genes overlapping an MPP8 or POLR2A peak, binned by expression level, from reanalysis of published ChIP-seq data^34^. MPP8 occupancy scales with transcriptional output in parallel with POLR2A, such that most transcribed genes carry an MPP8 peak. Error bars show 95% confidence intervals. **(b-d)** MPP8, POLR2A, H3K4me3 and H3K9me3 in mESCs at (**b**) *Eef1a1*, (**c**) *Gapdh*, and (**d**) *Rpl41*. MPP8 is enriched over the transcribed region and accumulates toward the TTS. H3K9me3 is absent throughout.

**Figure S14.**
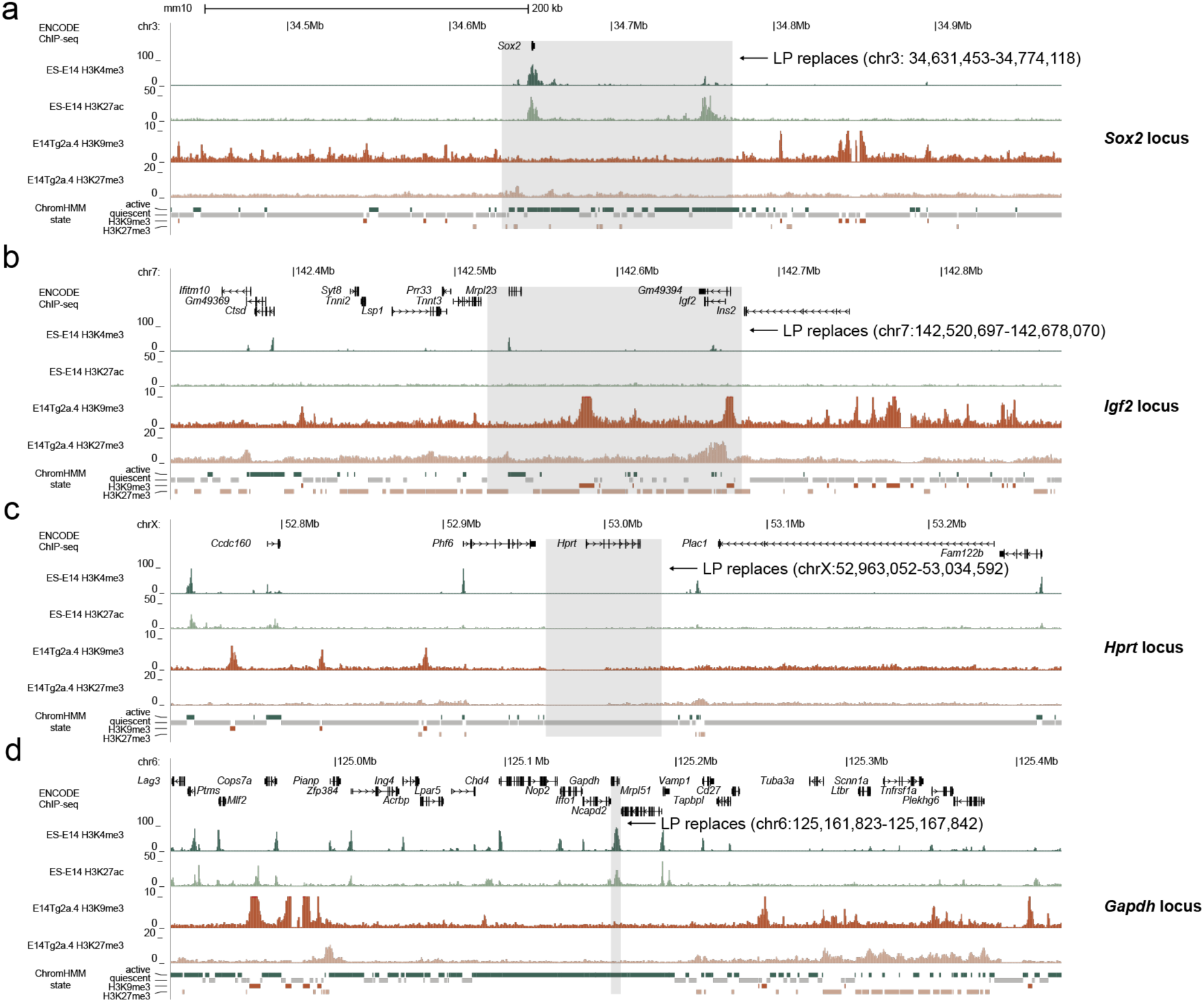
Chromatin contexts at landing pad-containing loci. ENCODE ChIP-seq and ChromHMM state assignments are shown at the following loci: (**a**) *Sox2*, (**b**) *Igf2*, (**c**) *Hprt*, (**d**) *Gapdh* loci (mm10). Shaded regions mark the intervals replaced by the landing pad. The four loci span a range of chromatin environments.

**Figure S15.**
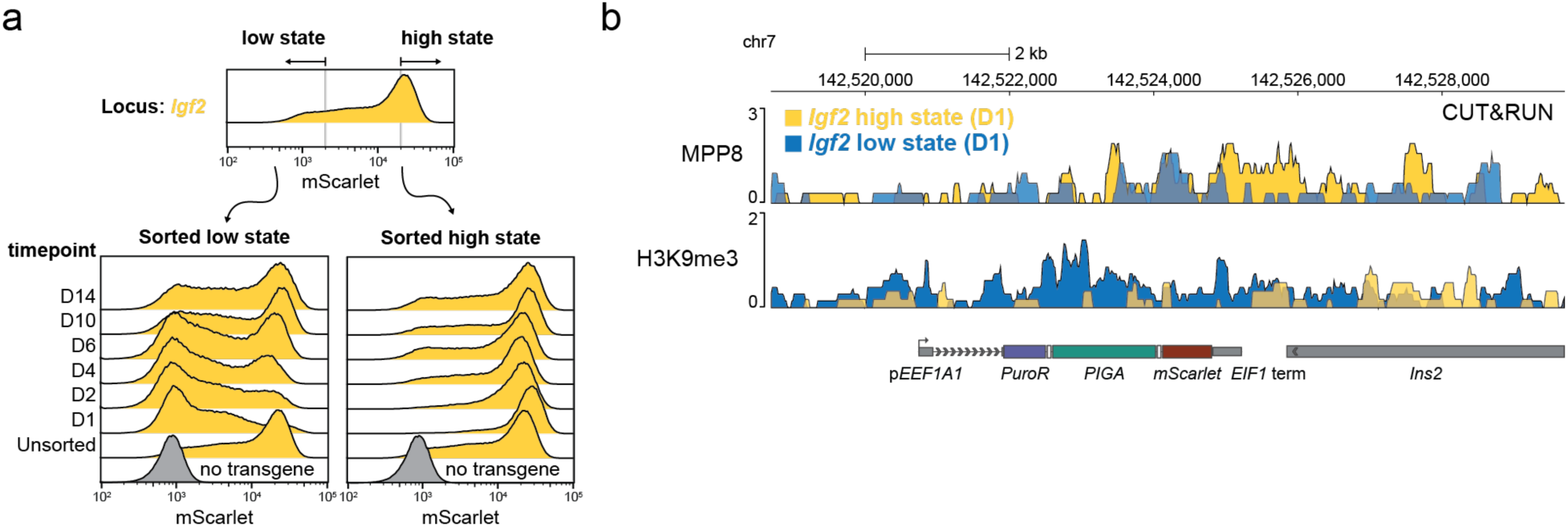
Transgene state interconversion at the *Igf2* locus. **(a)** Top: mScarlet expression of the landing pad transgene integrated at *Igf2*. Gates used to sort low and high populations are indicated. Bottom: mScarlet expression of each sorted population over 14 days, with unsorted cells and a no-transgene control shown for reference. Both populations re-established the starting bimodal distribution, indicating reversible switching rather than two stably inherited states. **(b)** MPP8 and H3K9me3 CUT&RUN at the integrated transgene in sorted high (yellow) and low (blue) populations one day after sorting. Transgene structure is shown below. MPP8 is enriched at the terminator region in the high state, while H3K9me3 is enriched in the low state.

**Figure S16.**
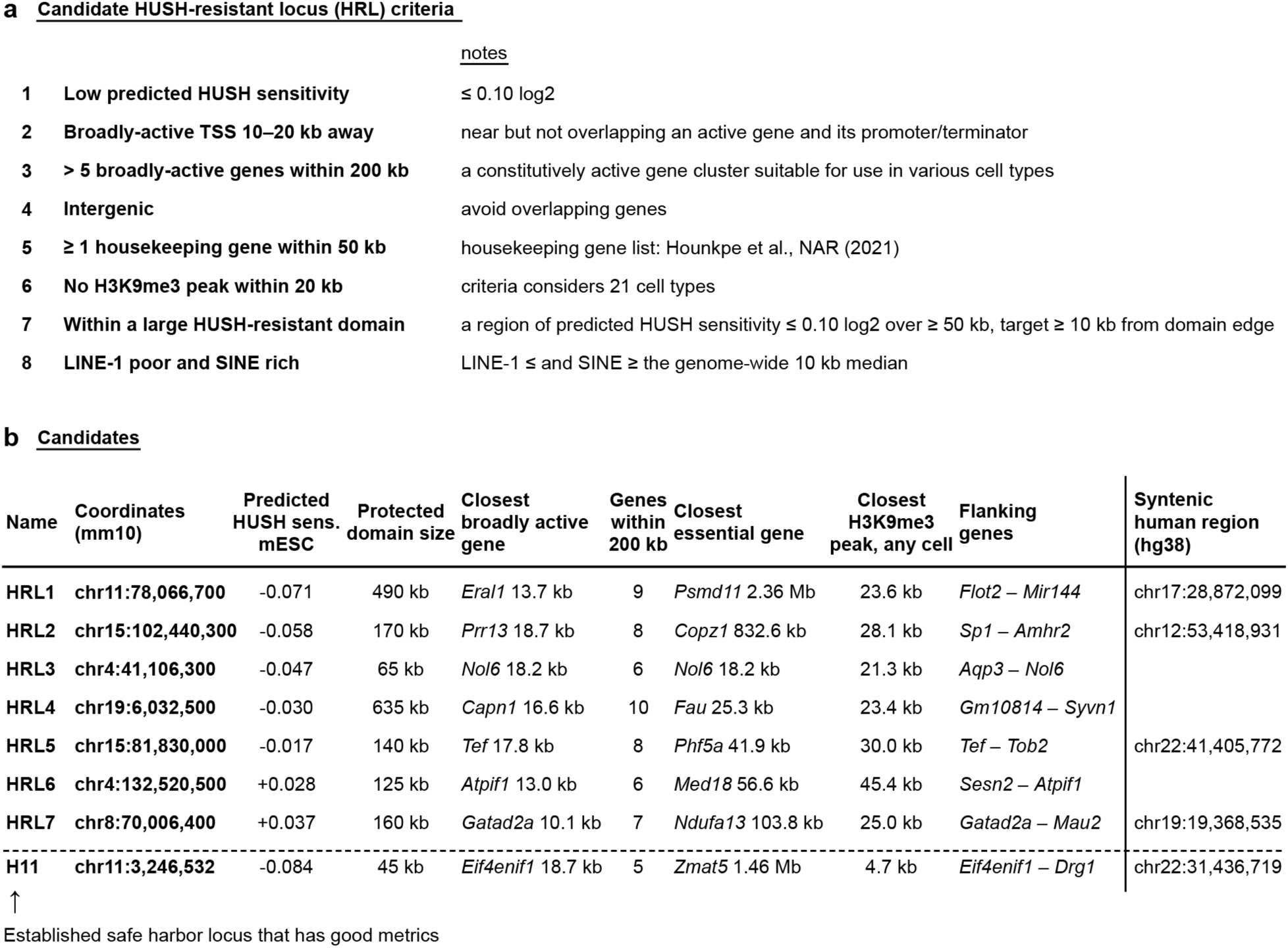
Identification of candidate HUSH-resistant loci (HRLs) (a) Criteria used to nominate 7 HUSH-resistant loci (b) Locus coordinates are for the mouse genome (mm10). Lifted over human coordinates are included when syntenic regions exist. These loci have not been tested, but are predicted to allow stable transgene expression. The established safe harbor locus H11 is also included because it fits many of these criteria.

## Methods

### Experimental methods

#### Mouse cells

Male R1 MPP8-AID-HA mESCs were a gift of Joanna Wysocka and were cultured as previously described^34^. These cells were used for TRIP experiments. All other experiments were performed using male C57BL/6J X CAST/EiJ (B6/C) mESCs with *Piga* knocked out^62^. These cells were cultured in 80:20 media as previously described^62^. Cells were tested for mycoplasma using a standard PCR-based protocol.

#### Yeast

*S. cerevisiae* strain BY4741 was cultured using defined Synthetic Complete (SC) medium with the appropriate amino acids dropped out as selective media.

#### Cloning landing pads, Cas9-gRNA, and small (<50 kb) transgene plasmids

The Big-IN landing pad plasmid pLP-PIGA2 (pLP300) (Addgene #168462) contains the insert pEEF1A1-PuroR-P2A-hmPIGA-P2A-mScarlet-EIF1pA flanked by loxM and loxP. Genomic PCR products containing ∼250 bp homology arms were cloned immediately outside the lox sites via BsaI Golden Gate assembly.

Guide RNAs (gRNA) for landing pad targeting were cloned into the plasmid pX330-gRNA (Addgene #158973). gRNAs for MPP8 knockout experiments were cloned into the plasmid PM166-BlasticidinR-gRNA. For both plasmids, complementary spacer oligos were annealed, leaving appropriate sticky-end overhangs. Annealed oligos were cloned using BbsI Golden Gate assembly.

Small transgene plasmids were all cloned using Gibson assembly. Gibson fragments were amplified from genomic DNA or other plasmids. Transgenes were assembled with a pUC19-based backbone with flanking loxM and loxP sites.

Plasmid sequence verification was performed by Plasmidsaurus.

#### Lambda red recombineering

The *GAPDH* and *Nanog* payloads were assembled starting from BACs obtained from BACPAC Genomics. The *HPRT1* payload was previously assembled^63^. BAC numbers are as indicated: *GAPDH* (RP11-841F11), *Nanog* (RP24-73P7). The stock BAC backbone was replaced by a Big-IN ready backbone (pLM1110 for *Nanog* and pJA240 for *GAPDH*) using lambda red recombineering.

Prior to recombineering, an IDT gBlock containing assembly arms (200 bp homologous to the flank regions of interest within each BAC) separated by a unique BsiWI site was cloned into the Big-IN backbones using BsaI Golden Gate assembly. This plasmid was linearized using BsiWI. An arabinose inducible lambda red plasmid (pKD46 cat. no. V007013; AmpR) was chemically transformed into the BAC (CmR) containing strains and selected with carbenicillin (Carb) and chloramphenicol (Cm).

To perform recombineering, the BAC+pKD46 strains were cultured overnight in LB+Carb+Cm at 30° C. Next, 1 mL of culture was inoculated into 49 mL LB+Carb+Cm supplemented with 0.2% arabinose in a 250 mL flask. Cultures were grown at 30°C 250 rpm until OD600=0.4-0.6 (∼3.5 hours). Cells were spun down at 4000xg at 4° C for 5 minutes. Cells were washed twice with 50 mL ice-cold diH2O, followed by centrifugation and supernatant decanting. The cells were then resuspended in 150 uL diH2O. 50 uL of suspension was mixed with 50 ng of BsiWI-linearized vector. This mix was transferred to 0.2 cm cuvettes and the cells were electroporated (Biorad MicroPulser) using the EC2 program. Immediately, the cells were transferred to 1 mL SOC media in a 1.5 mL tube and the cells were incubated for 1 hour at 30° C on a rolling drum. This mix was spread on LB+Kanamycin (Kan) plates. After ∼24 hours, resulting colonies were screened via colony PCR for junctions formed between the Big-IN backbone and the BAC.

Plasmid DNA was prepared by inoculating colonies in 5 mL LB+Kan for overnight culture at 30° C on a rotating wheel. Then 5 mL of culture was inoculated in 95 mL fresh LB+Kan in a 500 mL flask supplemented with 1:1000 CopyControl Induction Solution (CCIS25). Cultures were grown until OD600 neared 2.0. Then plasmids were prepared using the Xtra BAC midi kit according to manufacturer’s instructions. Plasmid sequences were verified by Plasmidsaurus Nanopore sequencing.

#### CRISPR/Cas9 editing of big DNA in yeast

The *GAPDH* and *Nanog* payloads were first transferred to yeast strain BY4741 using the standard lithium acetate transformation method^64^. The *HPRT1* payload was previously assembled in yeast. All payloads have LEU2 on the backbone, allowing selection with SC-LEU media and plates.

All edits to large payloads were done using CREEPY^44^. To add the *pEef1a1*-mNeonGreen transgene, gRNAs were designed at the insertion site or flanking a region of interest if replacement was desired. gRNA plasmids were cloned using annealed oligos with sticky ends suitable for Esp3I Golden Gate assembly into the gRNA-Cas9 plasmid (pJA019; HIS3). The transgene was PCR amplified using Q5 (NEB) with primer overhangs adding 50 bp arms homologous to the regions immediately flanking the cutsite(s). Then, the payload-containing yeast strain was lithium acetate transformed with 50 ng of each gRNA-Cas9 plasmid and 500 ng of PCR product. Transformations were plated on SC-HIS-LEU plates. After 48-72 hours at 30° C, colonies were screened via colony PCR for unique junctions formed between the transgene and the flanking payload regions. Candidate colonies were single colony streaked and replica plated on SC-HIS-LEU and SC-LEU to identify colonies that lost the gRNA plasmids. After plasmid sequence verification (see next paragraph), yeast strains could be used for subsequent edits (*e.g.,* promoter deletions) following a similar CREEPY protocol. The first edit described here was an insertion, but a clean deletion follows a similar conceptual protocol. In that case, a 300 bp IDT gBlock containing 150 bp homology arms on either end corresponding to the regions immediately flanking the desired deletion region were used as the repair template for CREEPY.

To prepare plasmids, yeast minipreps were made using 1 candidate according to manufacturer’s instructions (Zymoprep Yeast Plasmid Miniprep I). A total of 2 uL of miniprep was mixed with 50 uL of 10-beta electrocompetent bacteria cells (first diluted 1:2 in ice cold diH2O) on ice. Cells were transferred to a 0.2 cm cuvette and electroporated (Biorad MicroPulser EC2 program). Then the cells were transferred to a 1.5 mL tube containing 1 mL of NEB outgrowth media. The tubes were incubated 1 hour at 30° C on a rotating wheel and then plated on an LB+Kan plate. Plates were grown ∼24 hours at 30° C. One colony was inoculated in 5 mL LB+Kan media for overnight growth. Then 5 mL of culture was inoculated in 95 mL fresh LB+Kan in a 500 mL flask supplemented with 1:1000 induction solution (Biosearch Technologies CopyControl™ Induction Solution). Cultures were grown until OD600 neared 2.0. Then plasmids were prepared using the Xtra BAC midi kit according to manufacturer’s instructions. Plasmid sequences were verified by Plasmidsaurus Nanopore sequencing.

#### Landing pad integration

∼2M Δ*Piga* B6/C mESCs were plated into a 10 cm dish 2 days prior to transfection. On the day of transfection, the cells were dissociated with accutase. A total of 2M cells were mixed with 2 ug of each gRNA-Cas9 plasmid (see discussion above about cloning gRNAs into pX330-gRNA) and 6 ug of payload plasmid with appropriate homology arms in 100 uL of nucleofector solution (Mirus). This mix was transferred to cuvettes (Mirus) and nucleofected using the Lonza 2b nucleofector (program A-023). Cells were plated in a gelatin-coated 10 cm dish in 80:20 media. Puromycin (0.8 ug/mL) selection was applied from D1-D6. Then clones were picked by hand and expanded. Genomic DNA preps for each clone were prepared using the QIAamp DNA Mini Kit according to the manufacturer’s instructions. Using these preps, we genotyped each clone by performing PCR to confirm the formation of correct junctions at the target site. The unedited allele was also confirmed via PCR using primers that bind within that region.

#### Payload integration using Big-IN

Big-IN was performed using slightly different protocols for small and large payloads owing to backbone differences. Small payloads do not contain a blasticidin-resistance gene in the backbone whereas large payloads do. For small payloads, on D0 1M landing pad mESCs were mixed with 3 ug of payload plasmid, 1 ug of iCre plasmid, and 100 uL of nucleofector solution (Mirus). This mix was transferred to cuvettes (Mirus) and nucleofected using the Lonza 2b nucleofector (program A-023). A total of 30% of this mix was plated in a 10 cm dish containing 80:20 media. Media was changed daily. From D7-D12, 2 nM proaerolysin was added to the media.

For large payloads, on D0 5M landing pad mESCs were nucleofected with 5 ug of payload and 3 ug of iCre plasmid. On D1-2, cells were treated with 10 ug/mL blasticidin. All other steps are the same as for the small payloads.

On D12, 3-6 colonies were picked using a micropipette aided by a fluorescent microscope to identify integrants. The protocol is as described in the MPP8 knockout section.

Following expansion, colonies were genotyped by junction PCR, as well as PCRs against any remaining landing pad. Correct structure for large payloads was further validated using nanopore adaptive sampling (see below).

Correct clones were analyzed by FACS 2 passages (∼5 days) after clone picking.

#### Oxford Nanopore adaptive sampling to confirm correct payload integration

High molecular weight DNA was extracted from mESCs using the NEB Monarch kit (New England Biolabs (NEB) T3010L). Then, 3 μg of DNA were used for library preparation (Ligation sequencing DNA V14 (SQK-LSK114)) and barcoding (Ligation sequencing gDNA – Native Barcoding Kit 24 V14 (SQK-NBD114.24)). Adaptive sampling^65,66^ was performed using the Oxford Nanopore PromethION P2 solo instrument.

Adaptive sampling targets were supplied as a FASTA containing five classes of sequence. These classes included: 1) the chrX neutral locus landing pad region and its flanks (chrX:52,271,321–53,471,320), 2) the payload sequence, 3) a single ∼320 kb interval from each chromosome included as a low-pass measure of background coverage and copy number, and 4) all potential unwanted vector sequences (payload backbone, residual landing pad), and 5) a multi-*Mycoplasma* sequence set. The resulting data were analyzed as described below in the computational methods section.

#### Flow cytometry analysis of transgenic cell lines

Transgenic cell lines were grown for two passages following clone picking (∼5 days) in 12w dishes prior to analysis. On the day of analysis, cells were dissociated using accutase. Cell pellets were resuspended in PBS+2%FBS+1mM EDTA and strained into FACS tubes. DAPI was added just prior to analysis to mark dead cells. Analysis was performed using a Sony SH800S cell sorter. Approximately 100,000 live cells were analyzed per clone.

FCS files were analyzed using FlowJo v11. Events were first gated for singlets (BSC.A versus FSC.A -> FSC.H versus FSC.A) and then for live cells (DAPI-). Reported median values for each clone were calculated in FlowJo. These values were background subtracted using data for WT mESCs without a transgene.

#### Generating MPP8 knockout cell lines

MPP8 was knocked out in B6/C reporter lines using CRISPR/Cas9. A total of 100,000 cells were plated in 1 well of a 12-well plate. Next, 400 ng of each of the following plasmids was combined in a 1.5 mL tube with 125 uL Opti-Mem: pJA122 (PB), pJA665 (Mpp8-gRNA1), pJA666 (Mpp8-gRNA2). 6 uL of lipofectamine 2000 was mixed with 125 uL Opti-Mem in a separate tube. DNA and lipofectamine tubes were combined. After a 10-minute incubation, lipofection cocktails were added to the well containing cells. In a separate well, a control lipofection was performed using the following plasmids: pJA122 (PB), pJA667 (Scramble-gRNA1), pJA668 (Scramble-gRNA2). The control lipofection provided visual comparison when monitoring reporter derepression in the MPP8-targeted condition.

After 24 hours, media was changed and 10 ug/mL blasticidin was added. Media with blasticidin was replaced daily until D4, at which time the MPP8-targeted cells were passaged using accutase (5 mins incubation at 37° C, quench with DMEM+10%FBS, centrifuge 300x g 3 minutes, remove supernatant). The resuspended cell pellet was strained using a FACS tube cap strainer and 1000-2000 cells were plated in a single well of a 6 well plate containing media with blasticidin. Media with blasticidin was changed daily until large colonies formed.

Next, media was replaced with PBS and 3-6 bright colonies were picked with a fluorescent microscope using a p20 micropipette. Each colony was deposited into a well of a 96w round-bottom plate and dissociated for 3 minutes using accutase. Media was added to each well and then each colony was plated in 1 well of a 12 well plate in 80:20 media. Cells were expanded and reporter expression was analyzed using FACS. MPP8 knockout was confirmed by immunoblot.

#### Immunoblotting

Cell pellets (∼ 1×10^6^ cells) were washed in PBS and lysed in RIPA buffer supplemented with protease inhibitors for 20 min at 4 °C, followed by sonication and clearing by centrifugation at maximum speed for 10 min at 4 °C. Protein concentrations were determined by BCA assay (Pierce) according to the manufacturer’s instructions. Proteins were denatured in LDS sample buffer with TCEP at 80 °C for 10 min. Then 5 ug of protein was resolved on 4–12% NuPAGE gradient gels in MES running buffer and then wet-transferred onto methanol-activated PVDF membranes in NuPAGE transfer buffer overnight at 30 V at 4 °C. Membranes were blocked for 1 h at room temperature in 5% milk in TBST, then incubated overnight at 4 °C with primary antibodies against MPP8 (Proteintech 16796-1-AP, 1:20,000) and alpha-tubulin (Cell Signaling Technology 2148S, 1:1000) diluted in 5% milk in TBST. After three 10-min TBST washes, membranes were incubated for 2 h at room temperature with HRP secondary antibodies (Anti-rabbit IgG, HRP-linked #7074, 1:5,000) and washed three more times in TBST. Then, HRP substrate (Thermo Scientific) was added and the blots were imaged for chemiluminescence using a Bio-Rad gel doc imager.

#### Cloning barcoded transgene library for TRIP

The plasmid (pJA552) containing the pEef1a1-mNeonGreen-Eef1a1pA transgene was modified for TRIP using Gibson assembly. In TRIP, reporter locations are mapped using DpnII digestion and inverse PCR, requiring removal of all DpnII sites between the barcode and the nearest flank. Fewer DpnII sites were in the Eef1a1 promoter region than in the terminator region, so barcodes were placed in the 5’ UTR. To remove DpnII sites, the promoter region was segmented into PCR products spanning the sections between DpnII sites. DpnII sites were mutated (GATC->GAAC) at the junctions between overlapping PCR products. A bacterially-expressed mRFP1 placeholder with flanking BamHI sites was added in the 5’ UTR near 25 bp upstream from the start codon. The backbone fragment included flanking PiggyBac LTR sequences. This pre-barcoded plasmid is pJA878.

To prepare the barcoded library, 10 ug pJA878 was digested with BamHI and the non-mRFP1 fragment was gel-purified. This fragment was circularized using a bridging oligo oJA1999 (CCATGGTGGATCGGAGTAGCTGCCAGTGCGNNNNNNNNNNNNNNNNCTTGTGGCCGGCCCTTGTGACTGGGAAAAC) with Gibson assembly. Briefly, 100 ng oJA1999 and 1000 ng of BamHI-digested pJA878 in 10 uL were mixed with 10 uL of NEBuilder HiFi DNA assembly mastermix. The mix was incubated for 1 hour. The reaction was then column purified using the Zymo I PCR cleanup kit and eluted in 10 uL diH2O. A total of 2 uL of DNA was mixed with 50 uL of 10-beta electrocompetent bacteria cells (first diluted 1:2 in ice cold diH2O) on ice. Cells were transferred to a 0.2 cm cuvette and electroporated (Biorad MicroPulser EC2 program). Then the cells were transferred to a 1.5 mL tube containing 1 mL of NEB outgrowth media. The tubes were incubated 1 hour at 37° C on a rotating wheel. A total of 0.01% and 0.1% of this culture was plated on LB+Carb plates to allow colony number extrapolation. The rest of the culture was added to 50 mL LB+Carb in a 250 mL flask. This flask was grown overnight at 37° C and 250 rpm. Then, the plasmid library (pJA879) was midiprepped using the ZymoPURE II Plasmid Midiprep Kit according to manufacturer’s instructions.

#### Measuring HUSH sensitivity genome-wide using TRIP

The basic TRIP protocol was adapted from this report^67^. Two days prior to transfection, ∼2M R1 MPP8-AID-HA mESCs were thawed into a 10 cm dish. ∼2M Δ*Piga* B6/C mESCs were also plated into a separate 10 cm dish. The R1 line was the experimental cell line and the B6/C was as an auxin-refractory spike-in control. On the day of transfection, the cells from both lines were passaged with accutase and 5M cells were plated in a new 10 cm dish. After 2 hours, the lipofection cocktail was prepared. To prepare the cocktail, 10 ug of TRIP library (pJA879) and 3 ug of hyperactive piggyBac transposase plasmid (pJA122) were mixed with 625 uL Opti-MEM in a 1.5 mL tube. In a separate tube, 60 uL of lipofectamine 2000 were mixed with 625 uL Opti-MEM. The tubes were combined and incubated for 20 minutes. Then, the complete cocktail was added dropwise to the cell dish.

After 24 hours, the experimental and spike-in cell plates were dissociated with accutase and all GFP-positive cells within the sample were sorted into a new 10 cm plate. To clear out all episomes, cells were cultured for 8 days with passaging (1:8) occurring every 2 days. We then bottlenecked the experimental and spike-in populations. For the experimental conditions, we flow sorted 10,000 GFP-positive cells into 4 pools (pools 1-4) in a 12 well plate. For the spike-in population, we sorted 100 cells into 1 well of the 96-well plate. Each pool was expanded for 8 days with passaging every 2 days.

Next, the experimental and spike-in pools were dissociated. For each experimental pool, 4 10 cm plates were prepared. Into each plate, 10^7^ experimental cells and 10^5^ spike-in cells were mixed. An auxin analog was added to 2 plates (Indole-3-acetic acid, 500 uM). Each pool therefore has 2 replicates each for the auxin and no auxin conditions. Cells were cultured for 2 days, replacing media and auxin after 24 hours. At 48 hours, each plate was dissociated and 15×10^6^ cells were plated in new 10 cm dishes with the appropriate media conditions. At 72 hours from the start of differential auxin treatment, the cells from each plate were harvested. A total of 10^7^ cells were taken for RNA isolation and 5×10^6^ for gDNA isolation.

For the TRIP assay, expression for each reporter is calculated as the barcode count in the RNA divided by the count in gDNA. To prepare the RNA barcode library, total RNA was isolated using the Qiagen RNeasy Mini Kit with on-column DNase treatment according to the manufacturer’s instructions. For each sample, 5 ug of total RNA was reverse transcribed using the SuperScript IV kit. Briefly, 5 ug RNA, 1 uL 10 mM dNTPs and 1 uL of 2 uM gene-specific primer (oJA2118: GTGGATCGGAGTAGCTGCCAG) were combined and incubated at 65° C for 5 minutes prior to placing on ice for 1 minute. Then 4 uL of 10X SSIV buffer, 1 uL 10 mM DTT, 1 uL RNase-OUT, and 1 uL SSIV enzyme were added. This mix was incubated in a thermocycler with the following program: 10 minutes 55° C, 10 minutes 80° C, hold at 4° C. Next, illumina stub sequences were added via 4x PCR reactions per sample (reaction: 25 uL Q5^®^ High-Fidelity 2X Master Mix, 4 uL cDNA, 1.5 uL 10 uM oJA2119 (ACACTCTTTCCCTACACGACGCTCTTCCGATCTNNNNGGATCGGAGTAGCTGCCAGTGC), 1.5 uL 10 uM oJA2120 (GTGACTGGAGTTCAGACGTGTGCTCTTCCGATCTNNNNGTCACAAGGGCCGGCCACAA), and diH2O to 50 uL; thermocycler: 3:00 98°, 8×(0:10 98° C, 0:30 63° C, 0:30 72° C), 1:00 72° C, hold at 4° C). All 4 reactions were combined into a 1.5 mL tube and then cleaned up using 2.0X Cytiva Sera-Mag Select beads and eluted in 50 uL diH2O. Next, a final PCR step was performed to add illumina adapters and barcodes (reaction: 25 uL Q5^®^ High-Fidelity 2X Master Mix, 8 uL product from previous step, 1.5 uL 10 uM appropriate i7 primer, 1.5 uL 10 uM appropriate i5 primer, and diH2O to 50 uL; thermocycler: 3:00 98°, 5×(0:10 98° C, 0:30 65° C, 0:30 72° C), 1:00 72° C, hold at 4° C). Each reaction was then cleaned up using 1.2X Cytiva Sera-Mag Select beads and eluted in 20 uL diH2O. Each library was quantified using the Qubit 1x dsDNA HS Assay Kit.

To prepare genomic DNA libraries, DNA was isolated using the QIAamp DNA Mini Kit according to the manufacturer’s instructions. Next, illumina stub sequences were added through 2x PCR reactions per sample (reaction: 25 uL Q5^®^ High-Fidelity 2X Master Mix, 500 ng gDNA, 1.5 uL 10 uM oJA2119 (ACACTCTTTCCCTACACGACGCTCTTCCGATCTNNNNGGATCGGAGTAGCTGCCAGTGC), 1.5 uL 10 uM oJA2120 (GTGACTGGAGTTCAGACGTGTGCTCTTCCGATCTNNNNGTCACAAGGGCCGGCCACAA), and diH2O to 50 uL; thermocycler: 3:00 98°, 8×(0:10 98° C, 0:30 63° C, 0:30 72° C), 1:00 72° C, hold at 4° C). The 2 reactions were combined into a 1.5 mL tube and then cleaned up using 2.0X Cytiva Sera-Mag Select beads and eluted in 25 uL diH2O. Next, a final PCR step was performed to add illumina adapters and barcodes (reaction: 25 uL Q5^®^ High-Fidelity 2X Master Mix, 8 uL product from previous step, 1.5 uL 10 uM appropriate i7 primer, 1.5 uL 10 uM appropriate i5 primer, and diH2O to 50 uL; thermocycler: 3:00 98°, 5×(0:10 98° C, 0:30 65° C, 0:30 72° C), 1:00 72° C, hold at 4° C). Each reaction was then cleaned up using 1.2X Cytiva Sera-Mag Select beads and eluted in 20 uL diH2O. Each library was quantified using the Qubit 1x dsDNA HS Assay Kit.

To determine which barcodes were associated with the spike-in TRIP library, a sequencing library was prepared using gDNA from the spike-in cell population using the same protocol described in the previous paragraph.

Integration mapping was performed using inverse PCR. First, gDNA for each sample was DpnII digested (reaction: 10 uL 10X DpnII buffer, 2 ug gDNA, 2 uL DpnII, diH2O to 100 uL) for 16 hours at 37° C using a thermocycler with a heated lid. Digests were purified using the Zymo I PCR cleanup kit. A total of 5X volumes of binding buffer was added prior to column binding. Pure DNA was eluted using 2×50 uL diH2O elutions. Next, 2X intramolecular ligations were set up on ice per sample (reaction: 40 uL 10X Promega T4 DNA ligase buffer, 600 ng DpnII-digested DNA, 2 uL Promega T4 DNA ligase (20 U μl−1), and diH2O to 400 uL). Reactions were incubated for 16 hours at 4° C and then DNA was purified using phenol:chloroform:isoamyl alcohol extractions. Briefly, 100 uL diH2O was added to each reaction followed by 500 uL UltraPure™ Phenol:Chloroform:Isoamyl Alcohol (25:24:1, v/v). The mixture was vortexed and then centrifuged for 5 minutes at 10,000x g at room temperature. A total of 400 uL of the aqueous phase was put in a new tube and then the DNA was precipitated with 1 mL of ethanol and 40 uL 3M sodium acetate for 16 hours at −20° C. The DNA was then pelleted via centrifugation, washed with 70% ethanol, and resuspended in 30 uL diH2O. The purified DNA from each of the 2x ligation reactions per sample was combined.

Next, the ligated DNA was prepared for sequencing using a nested inverse PCR protocol. First, 2X iPCR step 1 reactions were setup for each sample (reaction: 50 uL Q5^®^ High-Fidelity 2X Master Mix, 12.5 uL ligated DNA, 0.3 uL 100 uM oJA2123 (CGCCAGGGTTTTCCCAGTCACAAG), 0.3 uL 100 uM oJA2121 (TTTTACGCATGATTATCTTTAACGTACGTC), diH2O to 100 uL; thermocycler: 3:00 95°, 13×(0:15 95° C, 0:30 65° C, 2:00 72° C), 7:00 72° C, hold at 4° C). Without purifying, iPCR step 2 was performed (reaction: 50 uL Q5^®^ High-Fidelity 2X Master Mix, 5 uL iPCR1 product, 0.3 uL 100 uM oJA2124 (ACACTCTTTCCCTACACGACGCTCTTCCGATCTNNNNCGTACGTCACAATATGATTATCTTTCTAG), 0.3 uL 100 uM oJA2120 (GTGACTGGAGTTCAGACGTGTGCTCTTCCGATCTNNNNGTCACAAGGGCCGGCCACAA), diH2O to 100 uL; thermocycler: 3:00 95°, 13×(0:15 95° C, 0:30 62° C, 2:00 72° C), 7:00 72° C, hold at 4° C). The 2x reaction sets for each sample were combined at this point. Finally, illumina adapters and barcodes were added (reaction: 25 uL Q5^®^ High-Fidelity 2X Master Mix, 1 uL iPCR2 product, 1.5 uL 10 uM appropriate i5 primer, 1.5 uL 10 uM appropriate i7 primer, diH2O to 50 uL; thermocycler: 3:00 95°, 19×(0:15 95° C, 0:30 65° C, 2:00 72° C), 7:00 72° C, hold at 4° C). Sequencing-ready products were purified using 0.8X Cytiva Sera-Mag Select beads and eluted in 20 uL diH2O. Each library was quantified using the Qubit 1x dsDna HS Assay Kit.

All libraries were pooled and sequenced using an Illumina NovaSeq X Plus (∼350M reads total).

#### Flow cytometry sorting and time course analysis of high and low transgene expression populations

Cell lines containing landing pads at *Sox2* and *Igf2* (Figure 6b) were grown in 10 cm dishes. On the day of sorting, cells were dissociated with accutase, resuspended in PBS+2%FBS+1mM EDTA, and strained. DAPI was added just prior to sorting using a Sony SH800S cell sorter. High and low mScarlet populations were gated according to Figure 6b. At least 1.5 million cells were sorted for each population (high and low expression states). 1 million cells for each state were replated in 1 well of a 6 well gelatin-coated dish for later use in CUT&RUN chromatin profiling.

For the population reversion timecourse experiment, 500,000 sorted cells for each population were plated in individual wells of a 6-well plate. Cells were dissociated and reanalyzed in the Sony SH800S sorter on days 1, 2, 4, 6, 10, and 14. In addition to analysis days, cells were passaged on days 8 and 12.

#### CUT&RUN

CUT&RUN analysis was performed on high and low expression populations 24 hours after sorting rather than directly after sorting to avoid problems due to disrupted membranes. At 24 hours, cells were dissociated using accutase. CUT&RUN was performed using the Cell Signaling Technology CUT&RUN Assay Kit (#86652S) according to the manufacturer’s instructions, with all volumes doubled to accommodate 500,000 cells per reaction. Briefly, cells were harvested at room temperature, washed twice in Wash Buffer supplemented with spermidine and protease inhibitors, and immobilized on activated Concanavalin A magnetic beads. Bead-bound cells were resuspended in Antibody Binding Buffer containing digitonin and incubated overnight at 4 °C with antibodies against H3K9me3 (Active Motif 39062, 1:50), MPP8 (Proteintech 16796-1-AP, 1:60), or rabbit IgG isotype control (CST 3900S, 1:20). Samples were washed in Digitonin Buffer, incubated with pAG-MNase for 1 h at 4 °C, washed again, and chromatin was digested by addition of calcium chloride for 30 min at 4 °C. Reactions were quenched with Stop Buffer containing RNase A and incubated at 37 °C for 20 min to release cleaved fragments, which were recovered in the supernatant after centrifugation and magnetic separation. DNA was purified using the Zymo DNA Clean & Concentrator-5 kit with 5 volumes of binding buffer, eluted in 15 µl EB, and quantified by Qubit dsDNA HS assay. Sequencing libraries were prepared from the purified DNA by end repair, dual-indexed adapter ligation (adapter concentration scaled to input mass), PEG-bead cleanup, and PCR amplification for a sample-specific cycle number determined by pilot qPCR, followed by a final bead cleanup and Qubit quantification prior to sequencing on an Illumina NextSeq 2000.

#### mRNA sequencing

mRNA sequencing was performed on 2 biological replicates of mESC clones containing the replace-*GAPDH* transgene inserted at the neutral locus on the X chromosome. Cell pellets (∼250,000 cells) were lysed in Zymo DNA/RNA shield and sent to Plasmidsaurus for 3’ mRNA sequencing. Libraries were sequenced on an Illumina NovaSeq X Plus.

#### Proaerolysin counterselection assay

Proaerolysin counterselects against cells expressing PIGA. To test for PIGA expression for the *Sox2* and *Igf2* landing pad cell line high and low expression states, 10,000 cells per state (performed in triplicate) were plated into individual wells of a 6 well plate in media containing 2 nM proaerolysin. As a negative control, the same number of *Piga* knockout mESCs were plated in triplicate. Counterselection was applied for 24 hours, which is enough time for proaerolysin to kill sensitive cells. After 5 additional days of growth, media was aspirated from each well and the cells were washed with PBS. Crystal violet (0.1%) in 10% ethanol was added to each well for 30 minutes. After 3 washes, each well was imaged. The total number of stained colonies was counted using python scripts.

### Computational methods

#### ChromHMM model training

A five-state ChromHMM model was trained using the ChromHMM software (v1.28)^68^ following the provided manual. Two of these states were lumped into 1 “active” chromatin state, as indicated in Figure S3. The chromatin tracks used for training are described in Figure S3.

#### Calculating substrate and locus contributions to HUSH sensitivity

Per-clone median fluorescence was background-subtracted using the median of the no-transgene line cJA016 (256 a.u.) and log2-transformed. MPP8 wild-type and knockout clones are independent cell lines rather than matched pairs, so values were averaged within arm before subtraction. HUSH sensitivity was defined as mean(log2 KO) − mean(log2 WT). Error bars, shown on both axes (vertical, *Eef1a1*; horizontal, chrX neutral locus), are the standard error of that difference of independent means, √(SEM_WT^2^ + SEM_KO^2^).

Sensitivity at the *Eef1a1* locus was regressed on sensitivity at the neutral locus using a hinge model, y = max(0, s(x − T)), fitted by least squares with the breakpoint from a dense grid search over T. The slope was solved in closed form at each candidate and the surrounding region was refined. The fit gave T = 2.89 and s = 1.80 (n = 9 constructs, residual sum of squares 0.323) and was preferred over a constant-offset model by ΔAICc = 23.6. Two independent 95% intervals on the breakpoint agree closely: a profile interval from the F statistic comparing fits with T fixed on a grid to the unconstrained fit, [2.64, 3.09], and a residual bootstrap over 3,000 resamples of the variance-inflated residuals, [2.69, 3.07], with a bootstrap slope interval of [1.57, 2.01]. The shaded band around the fitted line is the pointwise 95% bootstrap interval. Leaving out each construct in turn gave ΔAICc +17.4 to +22.7 and T between 2.71 and 3.00, including omission of L1ORF2_forw, whose weakest clone lies 2.3-fold above background and is therefore the construct most affected by the detection floor.

#### Nanopore adaptive sampling analysis

The adaptive sampling analysis pipeline was implemented using Bash scripts and was executed in a Slurm-managed high-performance computing (HPC) environment^69^. The Dorado analysis engine (v1.0.0)^70^ was used for basecalling, demultiplexing, and alignment. The raw POD5 files were transferred to the HPC for rebasecalling with the super-accuracy model dna_r10.4.1_e8.2_400bps_sup@v5.2.0. Because of its computational requirements, this model was used as a post-processing step rather than during real-time analysis. Following basecalling, unaligned BAM files were demultiplexed and aligned to the mouse genome assembly mm10. Extra contigs were added to the assembly that contained the payload, payload backbone, landing pad, and a multi-*Mycoplasma* sequence set. Genome-wide coverage tracks were generated using bedtools (v 2.30.0) genomecov^71^ and structural variants were identified using Sniffles2 (v2.6.3)^72^.

#### CUT&RUN analysis

FASTQ files were assessed with FastQC^73^, and trimmed with fastp (--detect_adapter_for_pe, minimum length 25 bp)^74^. A custom mm10 reference was built with a Python script that replaced the targeted endogenous interval with the integrated payload sequence in place. Reads were aligned with Bowtie2^75^ in local mode (--local --very-sensitive-local --dovetail --no-mixed --no-discordant -I 10 -X 700) and alignments were filtered to properly paired reads with MAPQ ≥ 20. Paired-end fragments <1 kb in length were extracted with bedtools, and counts-per-million scale factors (10⁶ / filtered fragments) were applied to both the bedGraph used for peak calling and 10-bp-bin bigWig tracks (deepTools^76^ bamCoverage --extendReads). Peaks were called with SEACR (v1.3)^77^ against the matched IgG control, and FRiP was calculated with bedtools intersect. Bigwig visualizations were generated using pyGenomeTracks^78^.

#### mRNA sequencing analysis

Reads were aligned to a custom reference comprising the mm10 primary assembly with the replace-*GAPDH* transgene insert added as an additional contig. Mouse annotations were taken from GENCODE vM25. Annotations for the insert’s human genes (*MRPL51*, *NCAPD2*, *IFFO1*, *NOP2*, *CHD4*) were lifted from GENCODE v44 using minimap2 (v2.28)^79^. Reads were aligned with STAR (v2.7.11b)^80^, deduplicated by UMI with UMI-tools^81^, and counted at gene level with featureCounts (subread v1.6.3)^82^ using strand-specific counting. Counts were normalized to counts per million. Graphics were made using Python scripts.

#### TRIP read processing

Read pairs were processed with fastp^74^ using different considerations for the two library types. Barcode-count libraries (RNA and gDNA) target a 60 bp amplicon in which mates overlap, so pairs were merged (--merge). Mapping (inverse-PCR) libraries were kept paired, since each mate carries genomic sequence from one side of the integration. Reads for both libraries were adapter-trimmed (--detect_adapter_for_pe), stripped of four random 5′ bases added for diversity during PCR, and quality-trimmed (--cut_right, window 4, mean Q20, minimum length 20). For each pool, the two technical replicates of the mapping library were concatenated before analysis.

#### Reporter integration-site mapping

Barcodes were extracted and integration sites were assigned using a modified version (modifications described below) of trip.pl from the TRIP Analysis Software Kit (v0.3.5)^67^ using 16 bp barcodes and the reporter’s constant flanking sequences. Integration sites were called from reverse mapping reads, which carry more genomic sequence per read than the forward read, and aligned to mm10 with bowtie2 (--very-sensitive-local)^75^. Within each barcode, alignments on the same chromosome and strand within 20 bp were clustered and the best-supported cluster reported together with its share of that barcode’s reads. For barcodes mapped in more than one pool, clusters were consolidated with coordinates taken from the single best-supported call rather than averaged. Barcodes resolving to more than one distinct cluster were removed. Barcodes were also removed if they mapped to the Y chromosome or to the ENCODE blacklist (v2)^83^. Barcodes were also removed if they mapped to a region within the reporter plasmid. Analysis used a modified trip.pl that corrects a read-to-locus misassignment in which alignments with unhandled CIGAR strings (routinely produced by local alignment) were credited to the preceding read’s position, inflating read support and occasionally outvoting the correct site.

#### Expression quantification and normalization

The trip.pl script was run once per pool, with the pool’s concatenated gDNA libraries defining a single barcode set against which each library was counted individually, so that a barcode cannot enter the analysis in one sample of a pool but not another. Expression for barcode *i* in library *j* was the depth-normalized RNA:gDNA ratio, E*ij* = ((r*ij*+1)/R*j*) / ((d*ij*+1)/D*j*). Because HUSH depletion de-represses a large fraction of integrations, total-count normalization is invalid between conditions. Offsets were instead estimated in three stages by median-of-ratios in log space: between replicates within a pool and condition, and between pools within a condition, both referenced to experimental barcodes, and between conditions referenced to 92 spike-in barcodes from an auxin-refractory reporter cell line added during the experiment. Fitted offsets were ±0.006, ±0.017 and ±0.141 log₂ respectively. Observations were filtered on gDNA ≥ 50 reads to reduce noise associated with low counts (gDNA counts are the denominator in expression calculations). Barcodes with at least two surviving observations per condition were merged across pools as an inverse-variance weighted mean, with fold changes computed within pool and replicate before combining.

Three measures are reported per barcode: expression with HUSH intact (−auxin), expression with HUSH degraded (+auxin), and HUSH sensitivity, defined as log₂ expression with HUSH degraded minus log₂ expression with HUSH intact.

#### Genomic annotation of TRIP reporters

Reporter integration sites were annotated against publicly available mm10 chromatin, transcription and genome-annotation datasets for mouse embryonic stem cells (Table S1). Coordinates were handled as 0-based intervals and every window was centered on the integration site. Neighborhood features were computed over five non-overlapping annular shells (site, 0–10, 10–50, 50–100 and 100–500 kb) rather than nested windows, so that promoter-proximal and long-range chromatin could be distinguished.

BigWig signal (H3K4me1, H3K4me3, H3K27ac, H3K27me3, H3K36me3, H3K9me3, POLR2A, MPP8 and DNase) was summarized per shell as the mean per measurable base pair, with the ENCODE blacklist (v2)^83^ and regions of low Umap/Bismap^84^ mappability removed from both numerator and denominator so that broad repeat-associated marks were not deflated relative to promoter marks at unique sequence; the masked fraction and data coverage of each window were retained as quality-control covariates, and the standard deviation and maximum across 1 kb bins were recorded alongside the mean. Local transcription was quantified from stranded RNA-seq coverage from the same experiment as the transcript quantification, log(1 + x)-transformed and resolved into sense and antisense relative to each reporter’s own orientation. Peak sets (downloaded from ENCODE) contributed site overlap and signed distance to the nearest peak, with per-shell counts for punctate factors (CTCF, EP300, RAD21, DNase) only. Repeat annotations were partitioned by class, and LINE-1 elements stratified by length (≥5 kb), divergence from the subfamily consensus (milliDiv ≤50 in active subfamilies) and orientation relative to the reporter; these are annotation-based and therefore unaffected by read mappability. A five-state ChromHMM segmentation, including H3K9me3 among its input marks, supplied per-shell state composition, the state at the integration site, flank asymmetry, and the geometry of heterochromatin and Polycomb domains (membership, signed boundary distance, domain size and fractional depth, merging segments across gaps of up to 10 kb). Further features described the gene neighborhood and its expression (active, housekeeping, bivalent, Polycomb-repressed and H3K9me3-marked gene counts, TPM statistics and distances to the nearest and nearest active transcription start site), lamina-associated and topologically associating domains, and GC and CpG composition. Columns were tagged as model features, quality-control variables or outcome-adjacent metadata, and only features were used as model inputs.

#### Gradient-boosted modeling and leave-one-chromosome-out validation

Chromatin features were used to predict three outcomes per reporter — expression with HUSH intact, expression with HUSH degraded, and HUSH sensitivity — using gradient-boosted regression trees (XGBoost 2.0.3, XGBRegressor). Hyperparameters were fixed a priori and never tuned against validation folds: 700 trees, learning rate 0.04, max_depth 5, subsample 0.8, colsample_bytree 0.5, min_child_weight 20, L2 penalty 2.0, histogram tree method, fixed seed. Early stopping was not used, so no fold informed model size. Missing values (10.1% of entries, across 103 of 456 features) were passed to XGBoost and handled by its native default-direction splits rather than imputed.

Models were validated by leave-one-chromosome-out (LOCO) across 20 folds — 19 autosomes and chrX, 253–828 reporters each — because neighboring integrations share features computed over the same ±500 kb annuli, so random *k*-fold would place a reporter’s near neighbors in the training set and overstate performance at new loci. Each fold’s model was fitted from scratch on the remaining chromosomes; out-of-fold predictions were pooled and scored as R² = 1 − SSE/SST against the outcome mean over 11,148 reporters. Pooled values were 0.234 (MPP8 intact), −0.026 (MPP8 degraded) and 0.421 (sensitivity); a negative value indicates worse out-of-fold prediction than the training mean, as expected when a feature set carries no information about an outcome. Per-fold R^2^ is reported alongside the pooled figure, which can otherwise conceal fold-to-fold spread larger than the differences being compared.

#### Model comparison

Where many models were fitted to compare feature sets (forward selection, assay substitution, shell-wise ablation, class removal, and the replication-timing and compartment comparisons) a lighter model configuration was used throughout (400 trees, learning rate 0.06, otherwise as above); no comparison mixes configurations. Features were grouped by annotation rather than by column, so that each forward-selection step added a complete assay across all its distance shells. To ask over what distance each assay is informative (Figure S5e), models were refitted on the features of a single annular shell at a time — site, 0–10, 10–50, 50–100 or 100–500 kb — one assay per model, and scored by held-out R^2^ under the same leave-one-chromosome-out folds. No features were permuted in this analysis: each curve reports the information carried by one shell of one assay, fitted from scratch, rather than the reliance of the full model on it. To separate the contributions of the H3K9me3 and transcription classes (Figure S5c), each class was fitted alone and then removed from the full model. The drop in held-out R^2^ on removal is the variance uniquely attributable to that class, reported as a percentage of the full model’s R^2^; the difference between a class fitted alone and its unique contribution is the variance it shares with the other class. Model differences were assessed by paired bootstrap over reporters (2,000 replicates, both models scored on the same resample), placing intervals on the difference rather than on two separately noisy R^2^ values. The barcode-sequence model is the sole exception to LOCO: barcode sequence carries no genomic information and therefore no spatial leakage, so it was fitted with random 5-fold cross-validation (500 trees, learning rate 0.05, colsample_bytree 0.6).

#### Genome-wide prediction and track generation

The mm10 genome (chr1–19, chrX) was tiled at 5 kb, giving 526,745 tiles. Each tile was treated as a hypothetical integration at the bin center and annotated by the same pipeline used for the measured reporters, using the identical annular shell geometry — integration site, 0–10 kb, 10–50 kb, 50–100 kb and 100–500 kb — so that a tile and a reporter carry the same 456 feature definitions. Predictions were made under leave-one-chromosome-out cross-validation: every tile on a given chromosome was scored by a gradient-boosted regression model (XGBoost; 700 trees, learning rate 0.04, maximum depth 5, subsample 0.8, colsample_bytree 0.5, minimum child weight 20, L2 penalty 2.0) trained only on reporters from the other 19 chromosomes, so no tile was predicted by a model that had seen its own chromosome. Of the 526,745 tiles, 454,237 (86.2%) were scored; the remainder fall in blacklisted or unmappable regions and were left unscored rather than imputed, with tracks broken rather than interpolated across them. For the chromosome-scale display, 5 kb tiles were averaged into 200 kb blocks of 40 tiles, and a block was drawn only where at least half its tiles carried a prediction. The same coverage mask was applied to the two read-derived framing tracks, because an unmappable block yields neither peaks nor ChIP signal and would otherwise read as genuinely signal-free. The transcription-axis track is the merged union of ENCODE ES-E14 H3K4me3, H3K27ac and DNase peak calls (143,016 raw intervals reduced to 92,176 after merging, since the three marks coincide at active promoters), counted as peak midpoints within a 100 kb window centered on each tile; the H3K9me3 track is the 10 kb bigWig average at each tile. Measured reporter sensitivity was summarized as a 2 Mb rolling mean evaluated at the center of each 200 kb block, so consecutive blocks share approximately 90% of their reporters; a block was drawn only where its 2 Mb window contained at least five reporters. The 2 Mb window was used rather than 200 kb because the reporters sample transposon landing sites (11,148 integrations over approximately 2.6 Gb, about four per megabase), so a 200 kb block contains a median of one reporter. The same window and minimum reporter count are used by the per-chromosome profile figures. For deposition, the per-tile predictions were written as a bedGraph with one interval per 5 kb tile, coordinate-sorted, and converted to bigWig with UCSC bedGraphToBigWig against mm10 chromosome sizes.

#### Modeling the barcode effect

Because each barcode lies in the 5′ UTR of the measured transcript where it may alter transcription or library preparation steps such as reverse transcription, we asked whether barcode sequence alone predicts each reporter’s expression and HUSH sensitivity. Barcodes are 16 nt by design (11,025 of 11,148 reporters; 72 are 15 nt and 51 are 17 nt) and were encoded as 405 sequence-only features: non-overlapping counts of all 1- to 4-mers (340), a positional one-hot encoding (16 positions × 4 bases), and barcode length. These were fitted with gradient-boosted regression trees (XGBoost; 500 trees, learning rate 0.05, max depth 5, subsample 0.8, colsample 0.6, min child weight 20, L2 = 2.0, fixed seed) under random 5-fold cross-validation. Leave-one-chromosome-out was unnecessary here, as barcodes are assigned to integrations at random and carry no genomic information. Performance was scored as R^2^ = 1 − SSE/SST on pooled out-of-fold predictions across 11,148 reporters.

Barcode sequence predicted expression without auxin (R^2^ = 0.193) and with auxin (0.317), the latter exceeding the 456 chromatin features, but did not predict HUSH sensitivity (−0.013). This technical variance is therefore common-mode and cancels in the between-condition difference.

#### Mapping HUSH sensitivity relative to transcription and H3K9me3 classes

Median HUSH sensitivity was mapped as a surface over two chromatin classes. The x axis is transcription, the mean of six bigwig signals (DNase, H3K27ac, H3K4me3, H3K4me1, POLR2A, H3K36me3); the y axis is H3K9me3. Both are mean bigwig coverage over the same 0–100 kb window centered on the reporter, plotted on a log10 scale clipped to the 5th and 95th percentile of each axis. Nodes were placed on a lattice of 2 axis units. Each node is the median sensitivity of the reporters within 5 units, drawn where at least 12 reporters contribute. White lines mark the quintile cuts of each axis. The color indicates five constant steps of 1.72× above a floor bin.

#### Distance decay for transcription and H3K9me3 effects on reporter HUSHing

For each of the 11,148 reporters we computed the distance from the integration site to the nearest H3K9me3 peak (ENCODE ES-E14 ENCFF925BSH) and to the nearest transcription-associated peak — the merged union of the H3K4me3, H3K27ac, DNase and EP300 peak sets and the ES-E14 enhancer annotation. A reporter inside an interval was assigned distance zero. Reporters were binned on fixed log-spaced edges (0, 1, 2, 5, 10, 20, 50, 100, 200, 500 kb, 1, 2 Mb) and each bin plotted at the geometric mean of its edges, at the median HUSH sensitivity of its reporters, with a 95% interval from 2,000 bootstrap resamples of that bin. Bins of fewer than 40 reporters were dropped. Both curves are truncated at the last bin the transcription field supports, since no reporter lies more than ∼500 kb from a transcription-associated peak. Half-loss distances are the point at which the binned median has moved halfway from the first to the last bin, by linear interpolation in log10 distance over bins of at least 25 reporters, with distance zero pooled into the 0–1 kb bin. 95% intervals come from 300 bootstrap resamples of the reporters.

#### Reanalysis of public MPP8 and POLR2A ChIP-Seq data to determine active protein-coding gene occupancy

For POLR2A, previously called NarrowPeaks were downloaded from ENCODE (ENCFF128LHX). For MPP8, peaks were called from raw reads. Reads for an mESC MPP8 ChIP-seq dataset^34^ (SRA: SRR20576861) were downloaded with an associated input control (SRA: SRR20576870). MPP8 peaks were called as follows: paired-end reads were trimmed with fastp (automatic adapter detection from read-pair overlap), aligned to UCSC mm10 with Bowtie2^75^ in end-to-end --very-sensitive mode, and duplicate-marked with Picard^85^. Alignments were filtered to properly paired, uniquely mapping reads (SAM flags 1804 excluded, MAPQ ≥ 30, autosomes and chrX/chrY only), and reads overlapping the ENCODE mm10 blacklist (v2)^83^ were removed with BEDTools^71^. Peaks were called with MACS2^86^ callpeak in paired-end mode (-f BAMPE, mouse effective genome size, q < 0.05, --keep-dup 1) against the matched input sample, blacklisted regions were removed from the narrowPeak output, and the fraction of reads in peaks was computed per sample as quality control.

Gene coordinates were taken from GENCODE vM25 and expression was assigned to each gene using an mESC RNA-seq dataset (ENCODE ENCFF827OZU, TPM). A gene was called active if TPM ≥ 1. A gene was scored as marked when a peak overlapped a 4 kb window centered on either its transcription start site or its transcription end site. Protein-coding genes were binned on log10(TPM + 1) in 0.2-wide bins from 0 to 3, and bins containing fewer than 40 genes were discarded, leaving 14 bins of 48 to 5,731 genes. Each bin is plotted at the median log10(TPM + 1) of its genes against the percentage of genes marked, with 95% Wilson confidence intervals on the proportion.

#### Predicting HUSH sensitivity for landing pad transgenes

Six landing pads, all of which were region replacements ranging from 6.0 kb (*Gapdh*) to 157.4 kb (*Igf2*), were annotated as described above, with features computed over the replaced footprint rather than a point. Each landing pad was scored using leave-one-chromosome-out models. Predicted sensitivity was compared with each landing pad cell line’s median log2 expression. Note that this approach leaves open the possibility that the insertion could have changed surrounding chromatin in a way that we are blind to.

#### Two-state kinetic modeling of transgene state switching

Flow cytometry files were gated sequentially on viable (FSC-A/SSC-A), single (FSC-A/FSC-H) and DAPI-negative cells. Because the two states are not separated by a resolved valley in every sample, the high-state fraction was defined by a fixed intensity threshold applied identically to all *Sox2* and *Igf2* samples: 10^3.709^ a.u. (the equal-posterior point of a two-component Gaussian fit to the unsorted distribution) for the primary analysis, varied over 10^3.650^–10^4.050^ a.u. as a sensitivity analysis (below).

The promoter state was modeled as a continuous-time Markov chain on a cycle of n_high active and n_low silent states with rate matrix Q built from per-state exit rates k_i; the two-state telegraph model (n_high = n_low = 1) has silencing rate k_s and reactivation rate k_r. State distributions were propagated analytically by eigendecomposition, p(t) = V exp(Λt) V⁻¹ p(0), and the predicted high-state fraction is the sum of p(t) over ON states. To absorb sorting impurity and instrument spillover rather than attribute them to kinetics, sorted populations were initialized as a mixture of the stationary distribution restricted to the sorted compartment and its complement, weighted by fitted purities q_high and q_low (each constrained to [0.5, 1]). Free parameters per locus were therefore {k_s, k_r, q_high, q_low, σ_tech}.

At ∼10^5^ cells per sample the binomial standard error on a fraction is ∼0.0015, negligible beside day-to-day technical variation, so observations were modeled as logit(f_observed) ∼ Normal(logit(f_model), σ_tech), with σ_tech estimated jointly with the rates (0.19–0.26 logit units). Negative log-likelihood was minimized by differential evolution followed by 15–25 Nelder–Mead restarts from random initializations, all converging to the same optimum (likelihood spread < 10⁻¹²). Both sorted arms were fitted simultaneously, with the unsorted reference included as an additional observation of the stationary high-state fraction.

Mean dwell times are the reciprocals of the exit rates, τ_high = 1/k_s and τ_low = 1/k_r; for a cyclic chain π_i ∝ 1/k_i, giving a steady-state high-state fraction f_ss = k_r/(k_s + k_r). At the primary threshold these were τ_high = 6.3 d, τ_low = 18.1 d, f_ss = 0.258 (*Sox2*) and τ_high = 15.0 d, τ_low = 8.8 d, f_ss = 0.630 (Igf2). Confidence intervals on f_ss and on the number of rate-limiting steps per phase were obtained by profile likelihood, taking the interval where 2Δ(negative log-likelihood) exceeded the χ^2^ 95% quantile.

Nested models were compared by likelihood ratio test (χ^2^ on the difference in free parameter count) and ranked by AICc. To ask which kinetic step differs between loci we fitted a nested series in which both rates are shared (M0), only the silencing rate is locus-specific, only the reactivation rate is, or both are (one, one and two additional parameters). Because several analysis choices are defensible, every test was repeated across a grid of settings; the settings varied were (i) the threshold, at 10^3.650^, 10^3.750^, 10^3.845^, 10^3.950^ and 10^4.050^ a.u., (ii) whether the unsorted reference was included as a steady-state constraint, and (iii) whether sort purities were shared between loci or fitted per locus.

#### Identification of candidate HUSH-resistant loci

We screen for sites combining low predicted HUSH sensitivity with a transcription-rich neighborhood. Gene models were taken from GENCODE vM25. A gene was called broadly active at TPM ≥ 1 in at least 90% of 62 ENCODE mouse polyA RNA-seq datasets spanning tissues and cell lines (5,377 genes). Housekeeping genes were taken from Hounkpe et al.^61^ and core-essential genes from Hart CEGv2^87^. The H3K9me3 peak set was the union of 163 ENCODE replicated-peak files across 21 biosamples.

A tile passed only if the following eight criteria held:

1. Predicted HUSH sensitivity ≤ 0.10 log2
2. Nearest broadly-active TSS > 10 kb and ≤ 20 kb away
3. More than 5 broadly-active TSS within ±200 kb
4. Intergenic, falling outside every gene body
5. At least 1 housekeeping TSS within ±50 kb
6. At least 20 kb from the nearest H3K9me3 peak in any of the 21 biosamples
7. At least 10 kb inside a resistant domain, defined as a contiguous run of tiles with predicted sensitivity ≤ 0.10 spanning at least 50 kb
8. LINE-1 fraction at or below, and SINE fraction at or above, the genome-wide 10 kb medians (0.1251 and 0.0553)

Seven loci passed these criteria. They are titled HUSH-resistant loci (HRL) 1-7. The established safe harbor H11 was scored using the same criteria for comparison, passing 5 of 8. It is listed because it is still predicted to be resistant to HUSH.

Each target was lifted to hg38. A human coordinate is included only where the orthologs of the flanking genes lie within 200 kb of the lifted base, the colinear block reaches at least 100 kb on both sides, and the lifted base falls within 5 kb of the requested one.

## Data accessibility

All sequencing data will be made available through GEO upon publication of this manuscript.

## Code accessibility

All code will be made available on GitHub upon publication of this manuscript.

## Acknowledgments

We thank members of the Boeke lab for support and helpful insight, both during data collection and manuscript preparation. Also, we thank Joanna Wysocka, Shiran Bar, and Marko Dunjic for graciously sharing the MPP8 degron mESC line and for helpful discussions about this work. Thank you to Aleksandra M. Wudzinska and Mark Grivainis for helping with Nanopore adaptive sampling. Special thanks to Vojislav Gligorovski for careful reading of the manuscript. Thank you to Cathrosette Meas, Oded Regev, Esteban Mazzoni, Timothee Lionnet, and Matt Maurano for helpful discussions. Thank you to Maria Trifas for help with immunoblotting. This work was supported by NIH grant RM1HG009491 and NSF grant MCB-2321745 to J.D.B.

## Author contributions

JTA and JDB conceived this project. JTA designed all experiments and performed the majority. RO performed CUT&RUN and provided valuable experimental ideas. JTA performed all data analysis. JTA drafted the manuscript. JTA and JDB edited the manuscript. All authors reviewed the manuscript.

